# PERK Supports Cytokine Translation in Airway Epithelial cells but is required to limit Influenza A Virus burden and Lung Injury In Vivo

**DOI:** 10.64898/2026.12.14.771602

**Authors:** Mona Ruban, Joseph Walzer, Amit Kumar, Zachary Liebesman, Zoe F. Mark, Matthew E. Poynter, Yvonne Janssen-Heininger, Ying-Wai Lam, Sydney Cohn-Guthrie, John F. Alcorn, Richard T. Cattley, Achyudhan R. Kutuva, Anil G. Jegga, Vikas Anathy

**Affiliations:** Department of Pathology and Laboratory Medicine, Larner College of Medicine, The University of Vermont, Burlington, VT 05405, USA; Department of Medicine, Larner College of Medicine, The University of Vermont, Burlington, VT 05405, USA; Vermont Biomedical Research Network Proteomics Facility, The University of Vermont, Burlington, VT 05405, USA; Department of Pediatrics, Division of Pulmonary Medicine, UPMC Children’s Hospital of Pittsburgh, University of Pittsburgh, Pittsburgh, PA 15260, USA; Department of Immunology, University of Pittsburgh, Pittsburgh, PA 15260, USA; Department of Computational and Systems Biology, University of Pittsburgh, Pittsburgh, PA 15260, USA; Division of Biomedical Informatics, Cincinnati Children’s Hospital Medical Center, Department of Pediatrics, University of Cincinnati College of Medicine, Cincinnati, OH, 45229

**Keywords:** IAV- influenza A virus, ER- endoplasmic reticulum, PERK- protein kinase R-like endoplasmic reticulum kinase, eIF4G1- eukaryotic translation initiation factor 4 gamma 1, RPS6- small ribosomal subunit protein eS6, dpi- days post infection

## Abstract

Severe influenza A virus (IAV) infection causes acute respiratory distress syndrome (ARDS), in which excessive cytokine production drives tissue injury. The unfolded protein response transducer PKR-like ER kinase (PERK) is phosphorylated during IAV infection. However, it is unknown whether PERK-mediated translational control contributes to cytokine production and could therefore be targeted to limit cytokine-driven lung injury. In human bronchial epithelial cells and primary mouse tracheal epithelial cells, IAV infection increased PERK phosphorylation and cytokine release. Pharmacologic PERK inhibition (GSK2606414) and siRNA mediated PERK knockdown reduced IL-6, IL-8, and CCL20 protein without reducing cytokine mRNA abundance, and polyribosome profiling showed depletion of cytokine mRNA from actively translating fractions, indicating translational regulation. This decrease was not accounted for by canonical eIF2α phosphorylation. Instead, phosphoproteomics identified eIF4G1 and RPS6 as PERK-mediated phosphorylation events. While type I interferon and viral titers were unaffected in vitro, prophylactic PERK inhibition in IAV-infected mice increased immune cell infiltration, airway and circulating cytokines, injury markers, IFN-β, and lung viral titers. Therapeutic inhibition of PERK phosphorylation initiated after the onset of infection increased airway viral titers without potentiating lung injury. Thus, PERK phosphorylation supports cytokine translation in airway epithelium, yet it limits IAV replication in vivo, and its inhibition during acute infection worsens rather than limits lung injury. These findings suggest that PERK supports cytokine production in airway epithelial cells through translational regulation but argue against PERK inhibition as a therapeutic strategy in acute influenza.

**Graphical Abstract:** 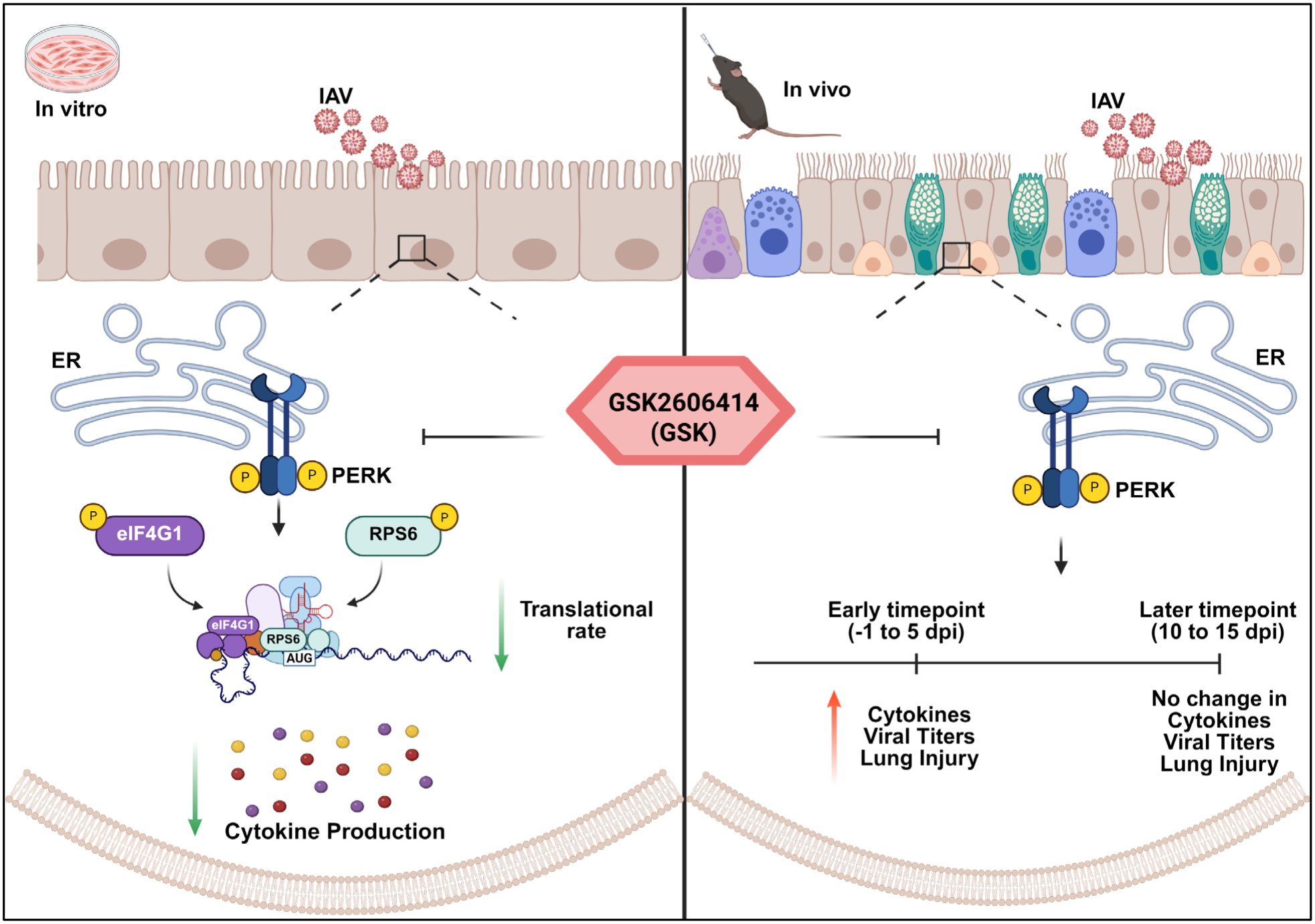

Image highlighting the discordance in cytokine and injury response following PERK inhibition (GSK2606414 treatment) during IAV infection between in vitro and in vivo models.

## Introduction

Influenza is a significant global health burden; the Centers for Disease Control and Prevention reports approximately 45,000 influenza-associated deaths annually in the United States (1–3). Acute respiratory distress syndrome (ARDS) represents a major cause of influenza-related mortality (4, 5) with excessive cytokine production contributing to tissue damage in ARDS. However, the molecular mechanisms that potentiate overt cytokine production during influenza remain poorly studied (6). Identifying and inhibiting the pathways that regulate excessive cytokine production during influenza infection could reduce the risk of lung damage and ARDS.

During influenza infection, viral glycoproteins, hemagglutinin (HA), neuraminidase (NA), and matrix protein 2 (M2) are rapidly synthesized and folded in the host endoplasmic reticulum (ER) (7–12). The increased demand for viral protein synthesis and perturbs ER homeostasis and activates an evolutionarily conserved pathway, the unfolded protein response (UPR) (13–16), which is composed of three canonical transducers: activating transcription factor 6 (ATF6), inositol-requiring enzyme 1 (IRE1), and PKR-like ER kinase (PERK) (17, 18). During influenza infection, individual UPR branches become activated and show distinct effects on viral replication and host immune responses. For example, specific H1N1 strains suppress PERK phosphorylation to promote viral replication (19), while chemical inhibition of PERK decreases coronavirus replication and lung injury (20). However, the effect of PERK signaling during active IAV infection and its role in influenza replication and cytokine production have been insufficiently described. Studies using viral mimetics and chemical activators of ER stress demonstrate that PERK signaling regulates pro-inflammatory cytokine production (21, 22). However, the mechanisms underlying PERK-mediated cytokine regulation and its consequences during live IAV infection remain unclear.

PERK is a serine/threonine kinase activated by trans-autophosphorylation at threonine 980 (Thr^980^) following dimerization during UPR activation (23). Activated PERK phosphorylates eukaryotic initiation factor 2 alpha (eIF2α) at serine 51 (Ser^51^), attenuating cap-dependent translation and reducing ER protein-folding load (24–26). Paradoxically, PERK phosphorylation promotes selective translation of stress-responsive mRNA transcripts, including activating transcription factor 4 (ATF4) (24, 27–29). The attenuation of global protein translation under PERK, coupled with the contrasting increase in cytokine and viral protein translation during IAV infection, suggests that cytokines could be a target of selective translation in epithelial cells under PERK phosphorylation (P-PERK). We therefore hypothesized that PERK phosphorylation during IAV infection enhances cytokine mRNA translation, amplifying inflammatory responses and contributing to lung injury.

Our studies demonstrate that pharmacologic inhibition of PERK in human bronchial epithelial cells (HBEC3-KT) and primary mouse tracheal epithelial cells (MTECs) using GSK2606414 (GSK) decreased cytokine production during IAV infection. IAV infection of epithelial cells resulted in enhanced cytokine/chemokine protein production, however, PERK inhibition reduced cytokine/chemokine protein levels without decreasing their mRNA abundance. To establish GSK target specificity, we therefore paired pharmacologic inhibition with siRNA-mediated PERK knockdown in our epithelial cell experiments to demonstrate similar decrease in cytokine production. Mechanistic analysis using polyribosome profiling identified that specific cytokines/chemokines are translated at a lower rate with PERK inhibition during IAV infection. Additionally, using phosphoproteomics, we identified that eukaryotic initiation factor 4 gamma 1 (eIF4G1) and ribosomal protein S6 (RPS6) were differentially phosphorylated with PERK inhibition and differentially associated in the polyribosome complex. Contrary to beneficial effects of PERK inhibition in vitro, prophylactic PERK inhibition in mice infected with IAV significantly increased immune cell infiltration, cytokine production, viral titers, and lung injury markers at acute time points. Therapeutic PERK inhibition showed no PERK-specific change in the above-mentioned outcomes. Together, these findings reveal a mechanistic link between PERK phosphorylation and cytokine translation during influenza infection in vitro, while demonstrating a discordance in cytokine and injury responses in vivo following IAV infection.

## Results

### Inhibition of PERK decreases pro-inflammatory cytokine release during IAV infection

To test the effect of PERK inhibition during IAV infection, HBEC3-KT cells infected with IAV (PR8) were treated with either GSK2606414 (GSK) or DMSO (vehicle control-VC). Uninfected cells (PBS) treated with GSK or VC were used as controls, and all conditions were analyzed at 48 hours post-infection (hpi), as we observed a significant amount of cytokine accumulation in culture supernatants at this time (Figure S1A). ER stress markers like the cleaved product of ATF6 (ATF6-50), along with PERK phosphorylation (P-PERK), were significantly elevated in the IAV groups compared to the PBS control at 48 hpi (Figure 1A, Figure S1B). P-PERK was significantly decreased in the IAV group with GSK treatment compared to IAV-VC, confirming inhibition of PERK phosphorylation (Figure 1A). GSK treatment did not affect ATF6-50 levels or IRE1α activation, as measured by the abundance of spliced *XBP1* following IAV infection, indicating no effect on other branches of the UPR (Figure 1A, Figure S1C). IAV infection increased pro-inflammatory cytokine/chemokine production compared with PBS controls, as measured in the culture supernatant; however, GSK treatment significantly decreased pro-inflammatory cytokine/chemokine production compared with the IAV-VC group (Figure 1B). Intracellular measurements of cytokines/chemokines also followed similar concentration trends as observed in the culture supernatants following P-PERK inhibition, confirming that the decrease in cytokines/chemokines may not be due to a secretion defect (Figure 1C). RT-qPCR analysis of select cytokine/chemokine mRNAs showed significant upregulation in the IAV groups compared to the PBS group. However, cytokine/chemokine expression was not significantly downregulated with P-PERK inhibition (Figure 1D), suggesting that the observed impact of the inhibitor on cytokine/chemokine abundance is not transcriptionally regulated by PERK phosphorylation status. These data suggest that PERK mediates cytokine/chemokine production during IAV infection in a translation-dependent process. While P-PERK inhibition decreased production of the cytokines IL-6, IL-8, and CCL20, it had no effect on IFN-β production during infection (Figure 1E, F). P-PERK inhibition did not alter IAV burden compared to IAV-VC as measured by TCID_50_ assay (Figure 1G). The lack of significant change in TCID_50_ and IFN-β levels between IAV-GSK and IAV-VC groups indicates that P-PERK inhibition decreases pro-inflammatory cytokines and chemokines while preserving the type-I interferon response and virus production.

**Figure 1:**
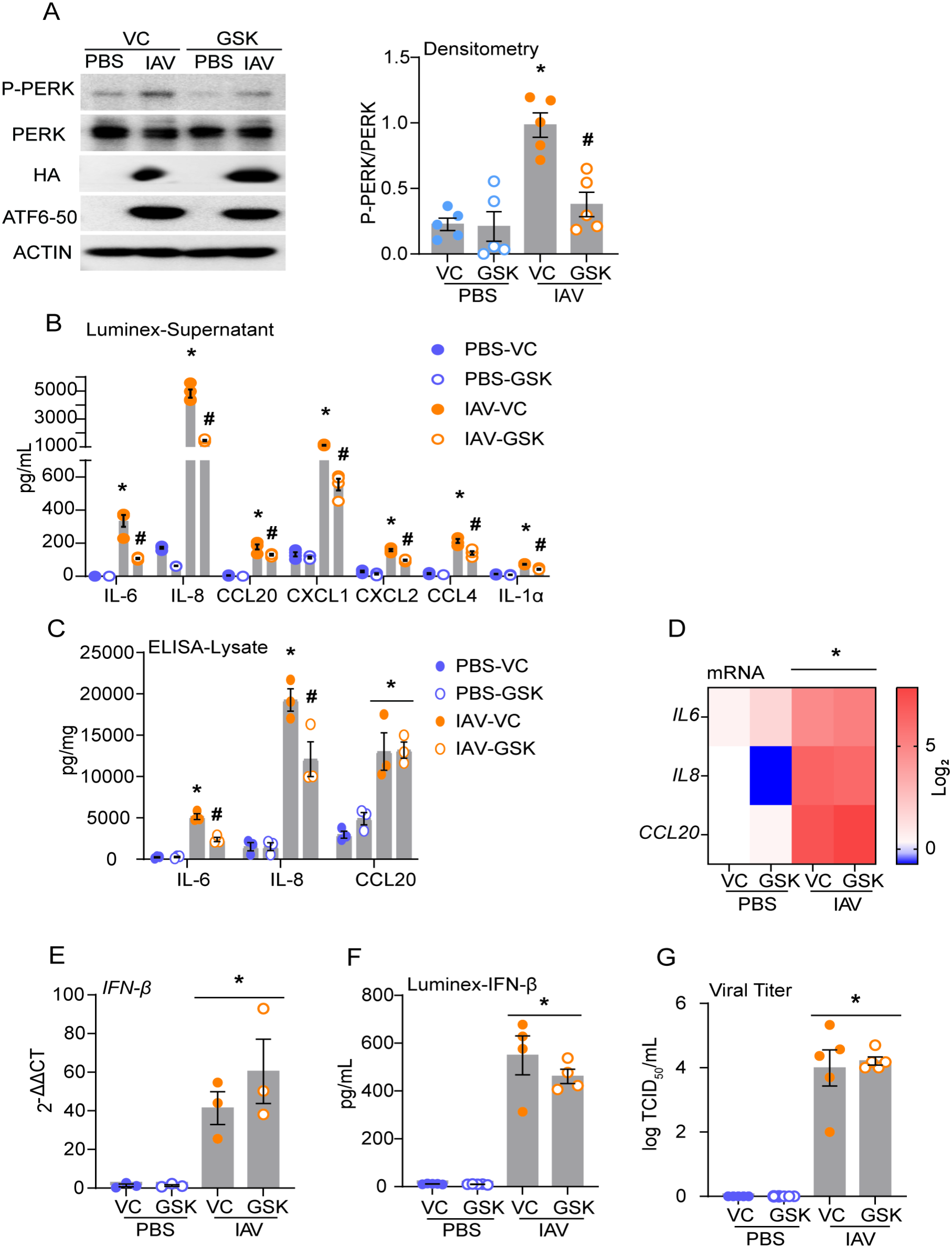
Inhibition of PERK phosphorylation decreases pro-inflammatory cytokine release during IAV infection **A)** Western blot analysis of IAV infected HBEC3-KT lysates (left) and quantification of P-PERK using ImageJ (right). **B)** Luminex Assay of cytokines and chemokines measured from the cell culture supernatants (n=6). **C)** Cytokines measured from cell lysates using ELISA (n=3). **D)** RT-qPCR analysis of cytokines measured from cell lysates (n=4). **E**) RT-qPCR of IFN-β (n=3). **F)** Luminex assay of IFN-β (n=4). **G)** TCID_50_ assay measuring viral titer from the cell culture supernatants (n=5). * *p* < 0.05 compared to PBS-VC group, # *p* < 0.05 compared to IAV-VC group by ANOVA followed by Tukey’s multiple-comparisons test. Data are expressed as mean ± standard error of mean (SEM).

### PERK knockdown decreases pro-inflammatory cytokine release during IAV infection

To further examine PERK’s impact, HBEC3-KT cells were transfected with either PERK (*EIF2AK3)* targeting siRNA or scramble control (Scr) prior to IAV infection. PERK knockdown (KD) was confirmed by decreased protein and mRNA levels compared with the Scr control (Figure 2A, B). PERK KD did not affect viral glycoprotein hemagglutinin (HA) level, suggesting that it is not reliant on PERK-dependent translational regulation (Figure 2A). Similar to our cytokine/chemokine measurements with GSK treatment, we observed a significant decrease in cytokine/chemokines following PERK KD in IAV-infected cells compared to IAV-Scr (Figure 2C). IAV-infected PERK KD cell lysates also showed a significant decrease in cytokines, suggesting that the decrease is due to a defect in cytokine production rather than secretion (Figure S2A). Consistent with our inhibitor experiments, PERK knockdown did not affect the type-I interferon response shown by IFN-β levels (Figure 2D) or viral titers (Figure 2E).

**Figure 2:**
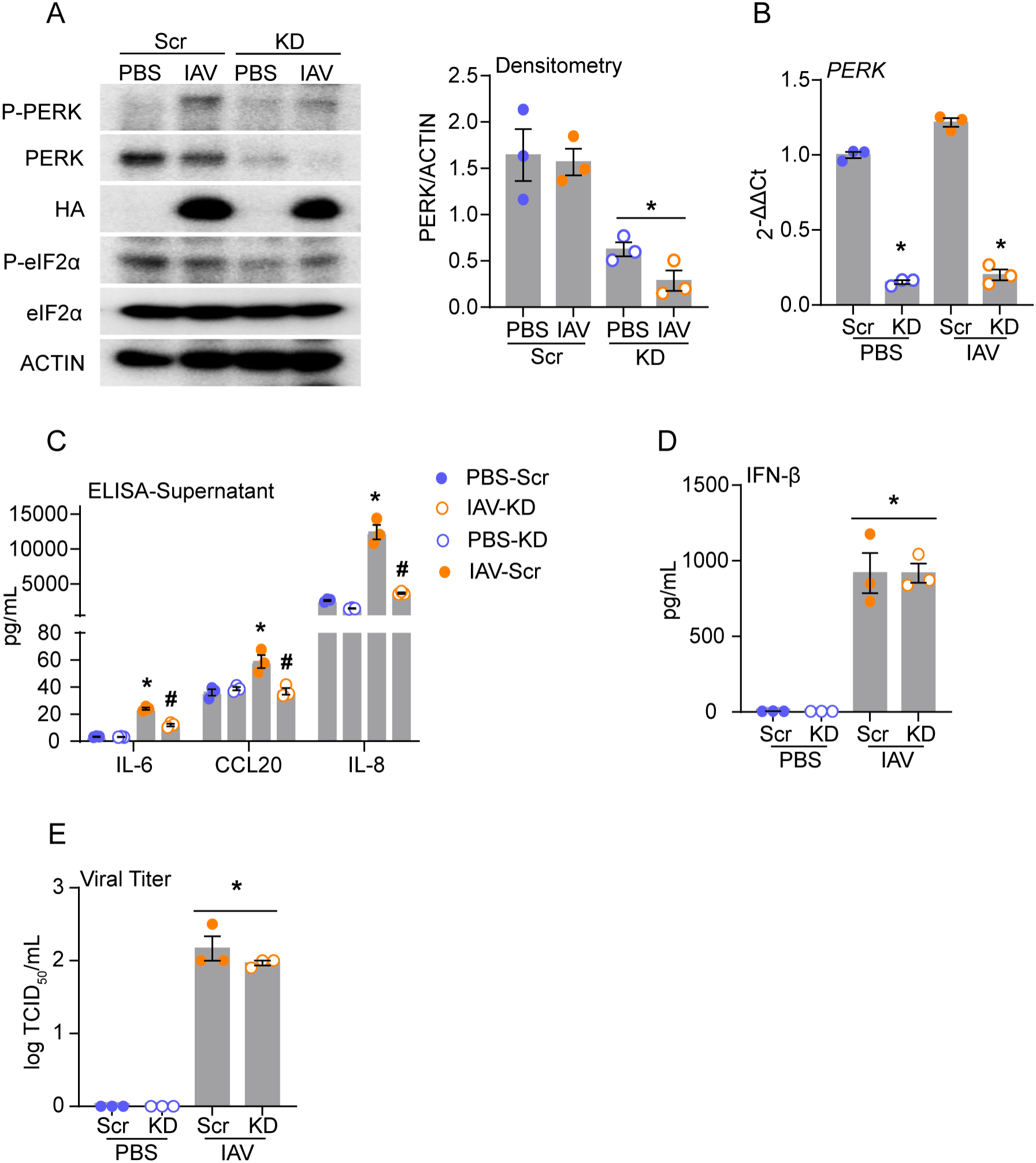
PERK knockdown decreases pro-inflammatory cytokine release during IAV infection **A)** Western blot analysis from siRNA-treated HBEC3-KT lysates infected with IAV (left) and quantification of PERK using ImageJ (right). **B)** RT-qPCR of *PERK* measured from cell lysates (n=3). * *p* < 0.05 compared to scramble (Scr) group by ANOVA followed by Tukey’s multiple comparisons test and data are expressed as mean ± standard error of mean (SEM). **C)** Cytokines measured from supernatants using ELISA (n=3). **D)** IFN-β measured from supernatants using ELISA (n=3)**. E)** TCID_50_ assay measuring viral titers from the supernatants (n=3). * *p* < 0.05 compared to PBS-Scr group, # *p* < 0.05 compared to IAV-Scr group by ANOVA followed by Tukey’s multiple-comparisons test. Data are expressed as mean ± standard error of mean (SEM).

### PERK-mediated cytokines are translationally regulated during IAV infection

Upon activation, PERK’s kinase domain phosphorylates eukaryotic translation initiation factor 2 alpha (eIF2α). eIF2α phosphorylation inhibits global protein translation while allowing selective translation of ATF4 (28). Our observations in Figure 1 showed that the decrease in cytokine/chemokines was not transcriptionally controlled (Figure 1D). To investigate whether the translational rate of cytokines under PERK phosphorylation and inhibition is altered, we employed polyribosome profiling (30, 31) (Figure 3A, and methods). Separation of ribosomal complexes by sucrose density gradient was confirmed by assessing the distribution of small ribosomal subunit protein eS6 (RPS6) across the fractions (32, 33). RPS6 is part of both free and actively translating 40S ribosomal subunits, and hence there is an abundant pool of free RPS6 relative to those engaged in translation. During density centrifugation, both free and 40S-associated RPS6 accumulate in the lighter fraction (fractions 1 and 2), and only polysome-associated RPS6 accumulates in the denser fraction (fraction 3). Consistent with this, we measured abundant RPS6 in the lighter fractions compared with the denser fractions, indicating successful polyribosome fractionation using sucrose density-based ultracentrifugation (Figure 3B). As observed before, cytokine/chemokines in the supernatants were significantly decreased with GSK treatment during IAV infection compared to the IAV-VC group in our polyribosome experiments (Figure 3C, E, G). Next, we quantified cytokine/chemokine mRNA abundance across the fractions with IAV infection, with or without GSK treatment, using RT-qPCR. We found that mRNAs for IL-6, IL-8, and CCL20 were significantly higher in the polyribosome fraction 3, indicating enhanced translational activity in the IAV-VC group relative to PBS groups. However, IAV-infected cells with GSK treatment showed ∼50% decrease in the mRNA for these pro-inflammatory cytokines and chemokines, indicating reduced translational activity compared to the IAV-VC group (Figure 3D, F, H). These data show that GSK treatment reduces cytokine/chemokine production via translational regulation downstream of P-PERK.

**Figure 3:**
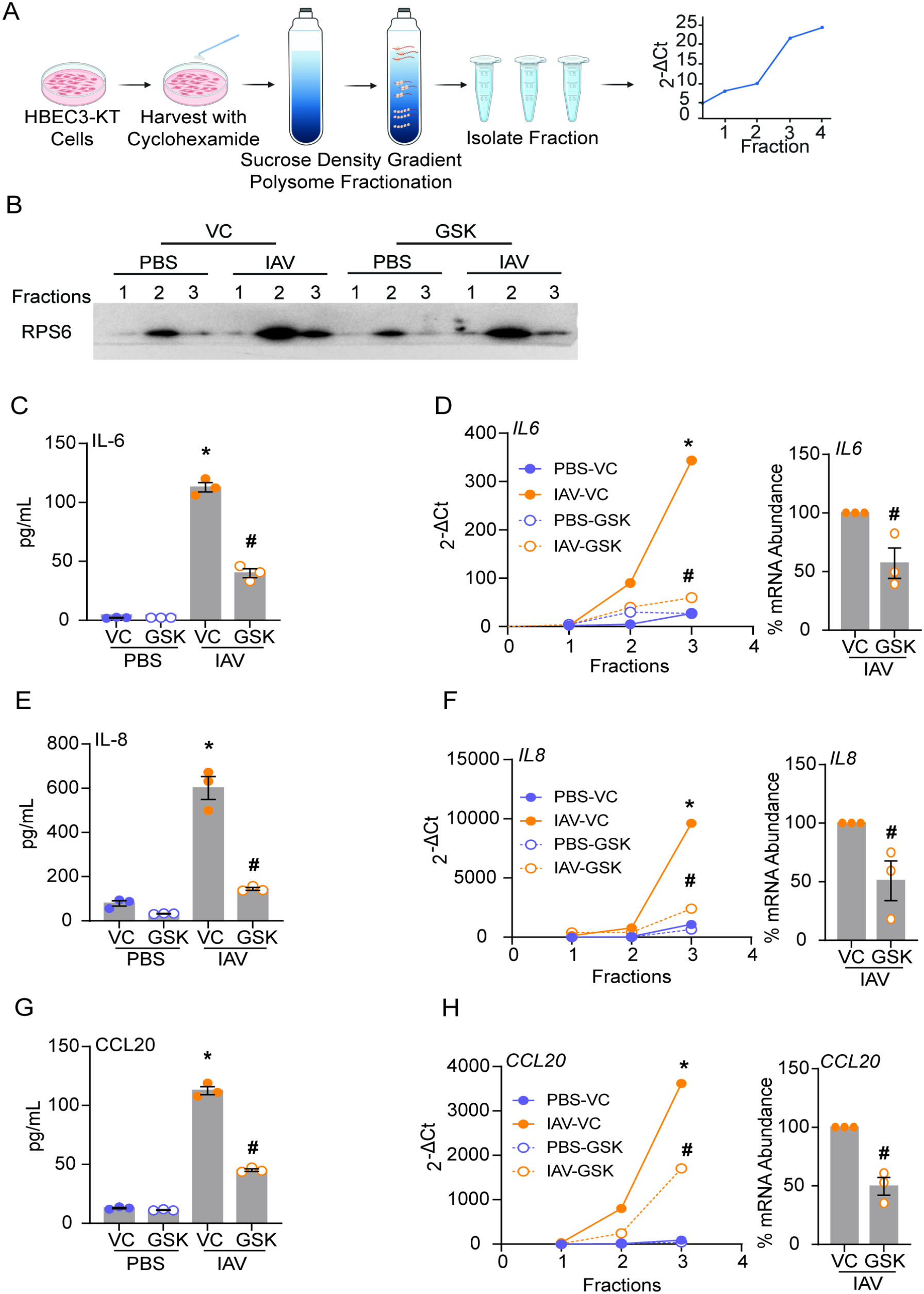
PERK-mediated cytokines are translationally regulated during IAV infection. **A)** Schematic showing the workflow of the polyribosome isolation procedure from cell lysates generated using BioRender. **B)** Western blot analysis of RPS6 abundance in fractions (1,2,3) from cell lysates. **C)** IL-6 measured from supernatants using ELISA (n=3). **D)** Panel showing RT-qPCR of *IL6* mRNA measured from different fractions (left) and the respective quantification as a percentage of IAV-VC group in the polyribosome fraction (right, n=3; # *p* < 0.05 compared to IAV-VC group by unpaired, two-tailed Student’s *t*-test. Data are expressed as mean ± standard error of mean (SEM)). **E)** IL-8 measured from supernatants using ELISA (n=3). **F)** Panel showing RT-qPCR of *IL8* mRNA measured from different fractions (left) and the respective quantification as a percentage of IAV-VC group in the polyribosome fraction (right, n=3; # *p* < 0.05 compared to IAV-VC group by unpaired, two-tailed Student’s *t*-test. Data are expressed as mean ± standard error of mean (SEM)). **G)** CCL20 measured from supernatants using ELISA (n=3). **H)** Panel showing RT-qPCR of *CCL20* mRNA measured from different fractions (left) and the respective quantification as a percentage of IAV-VC group in the polyribosome fraction (right, n=3; # *p* < 0.05 compared to IAV-VC group by unpaired, two-tailed Student’s *t*-test. Data are expressed as mean ± standard error of mean (SEM)). * *p* < 0.05 compared to PBS-VC group, # *p* < 0.05 compared to IAV-VC group by ANOVA followed by Tukey’s multiple-comparisons. Data are expressed as mean ± standard error of mean (SEM).

### Phosphoproteomics identifies eukaryotic translation initiation factors (EIFs) and RPS6 as downstream effectors of P-PERK inhibition

EIF2α is one of the canonical common substrates for kinases under the integrated stress response pathway (ISR), including PERK (34, 35). We used a small-molecule inhibitor, ISRIB, that prevents eIF2α phosphorylation by activation eIF2B in our in vitro model of PR8 infection and measured its effects on cytokine production (36, 37). Phosphorylation of eIF2α (P-eIF2α) increased following IAV infection and was decreased with ISRIB treatment relative to IAV-VC alone (Figure 4A). However, GSK treatment increased P-eIF2α in both infected and uninfected controls relative to both VC and ISRIB groups, contrary to the PERK kinase cascade during IAV infection (Figure 4A). While both ISRIB and GSK treatment significantly decreased cytokine/chemokine production following infection compared to the IAV-VC group, the decrease in the GSK treatment group was significantly lower than in the IAV-ISRIB group (Figure 4B). The translation initiation process involves a concerted assembly of eukaryotic translation initiation factors (eIFs), forming a stable ternary complex eIF-GTP-Met-tRNA to capture the 5’ methylated cap of mRNA to initiate translation (38) (Figure S3A). While eIF2α binding to the ternary complex is the rate-limiting step that determines translational initiation, other eIFs are also known to be stress-responsive (27, 39, 40). To identify other eIFs that are differentially regulated by PERK during IAV infection, we conducted phosphoproteomics from human bronchial epithelial cells that were infected with IAV or PBS and treated with GSK or VC. Western blot of P-PERK confirmed a decrease in PERK phosphorylation with GSK treatment following infection compared to IAV-VC (Figure S3B). Phosphoproteomics analysis identified 29,757 peptide isoforms (21,167 phosphorylated), mapping to 12,522 unique phosphosites or multi-site combinations, of which 8,462 (IAV-VC vs. PBS-VC) and 8,461 (IAV-GSK vs. IAV-VC) had sufficient replicate quantification for differential testing. IAV infection alone differentially phosphorylated 381 sites (moderated t-test, Benjamini-Hochberg adjusted p < 0.05). Among them, 315 sites increased (Fold change > 1.5) and 66 sites decreased significantly (Fold change < 0.666) with infection relative to PBS controls. 72 sites were differentially phosphorylated in the IAV-GSK group compared to IAV-VC, of which 27 were increased (Fold change > 1.5) and 45 were decreased (Fold change < 0.666) following GSK treatment in the infected group (moderated t-test, Benjamini-Hochberg adjusted p < 0.05) (Figure 4C, D). The quadrant plot shows that 90% of sites that were increasingly phosphorylated during infection were decreased with GSK treatment (Figure 4E). Venn diagram shows reversal of 31 phosphorylation candidates that were increased with infection alone (Figure 4F). Neither proline-directed (odds ratio 1.27, Bonferroni-adjusted p = 0.11), basophilic (odds ratio 1.25, Bonferroni-adjusted p = 0.16), nor acidic CK2 (odds ratio 0.85, Bonferroni-adjusted p = 0.53) phosphorylation motifs were significantly enriched among infection-induced phosphosites compared with all identified serine/threonine phosphosites (Figure 4G). Among the phosphosites quantified, RPS6 Ser²³⁶, Ser²⁴⁰ and Thr²⁴¹ showed significantly increased phosphorylation during IAV infection which was significantly decreased under P-PERK inhibition (supported by 3 PSMs for the Ser²⁴⁰ peptide carrying an unlocalized second phosphorylation and 1 PSM each for the doubly localized Ser²³⁶/Ser²⁴⁰ and singly phosphorylated Thr²⁴¹ peptides), and eIF4G1 Ser¹²³¹ (supported by 25 PSMs) was also differentially regulated in the same manner as RPS6 (Figure 4C, 4D, 4H). Serine/threonine kinases p70S6K1 (RPS6KB1), MAPK1, CDK1, and mTOR are upstream kinases of RPS6 (P-RPS6) and eIF4G1 (P-eIF4G1) phosphorylation (41–43). Although phosphorylation of RPS6KB1 (Ser447; FC = 1.56, adjusted p = 0.009) and MAPK1 (Tyr187; FC = 1.66, adjusted p = 0.019) increased upon IAV infection, none of the quantified phosphorylation sites on RPS6KB1, MAPK1, CDK1, or mTOR were significantly reduced by GSK treatment during infection (Figure 4H). There was also no statistically significant change in the total protein levels of eIF4G1, RPS6, and their canonical upstream kinases (Figure S3C, S3D). After identifying eIF4G1 and RPS6, we measured their relative abundance across all three polyribosome fractions and found that they were both elevated upon IAV infection compared with PBS and were significantly decreased by GSK compared with IAV-VC in the polyribosome fraction (Figure 4I). These data show that the translation of cytokines under P-PERK is not accounted for by P-eIF2α signaling alone and suggest translational regulation by P-eIF4G1 and P-RPS6, during IAV infection in lung epithelial cells. Although a clear functional role has not been mapped to either of their phosphorylation sites, there is accumulating evidence showing decrease in ribosome assembly and 5’cap-dependent translation initiation when eIF4G1 is phosphorylated (not specific to Ser^1231^). Collectively, these data suggest that cytokines are translated in a cap-independent manner under PERK phosphorylation during IAV infection.

**Figure 4:**
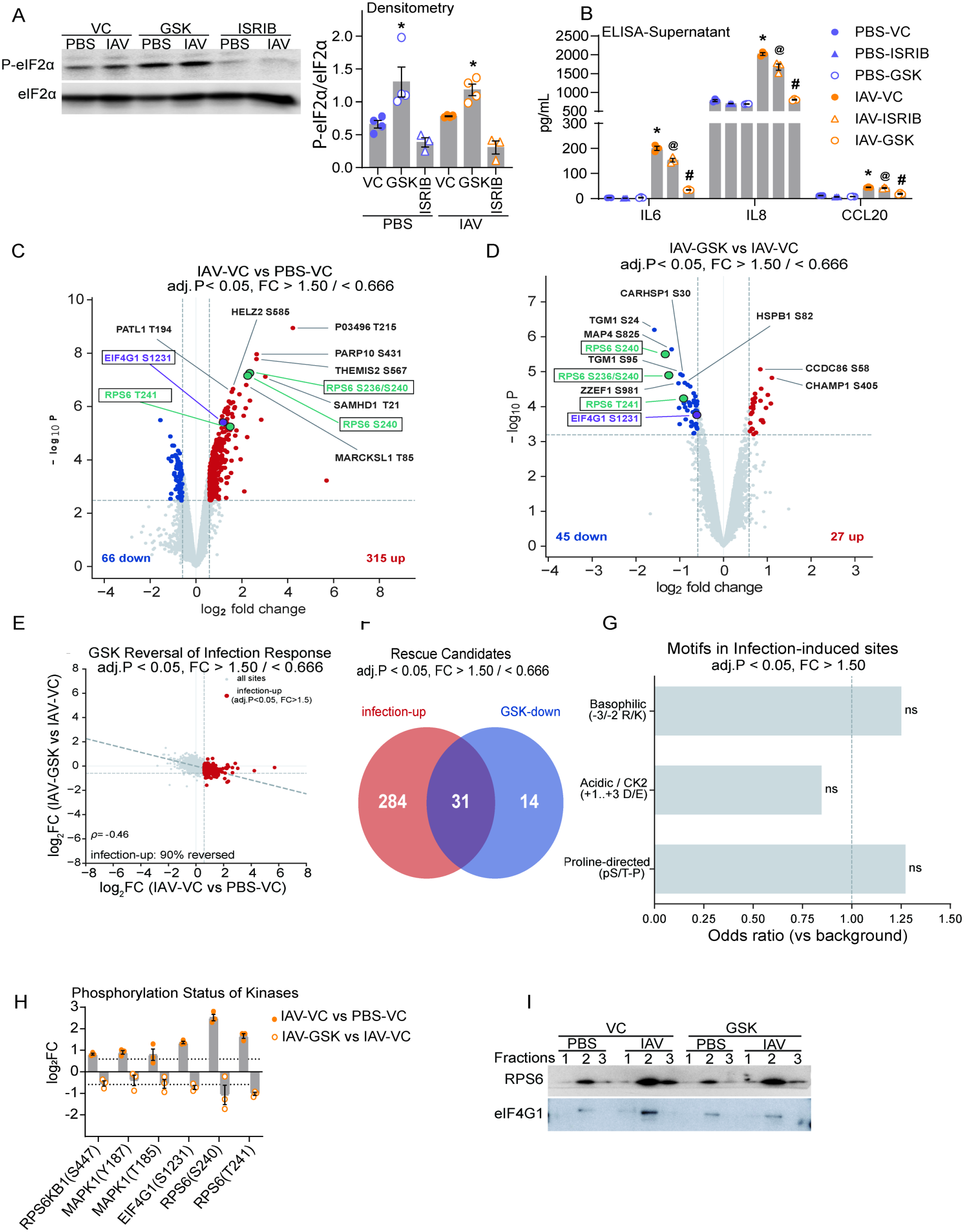
Phosphoproteomics identifies eukaryotic translation initiation factors (eIFs) and RPS6 as downstream effectors of P-PERK inhibition. **A)** Western blot analysis of P-eIF2a from HBEC3-KT cell lysates (left) quantification of P-eIF2α using ImageJ. **B)** Cytokines measured from cell supernatants using ELISA (n=3). * *p* < 0.05 compared to PBS-VC groups, # *p* < 0.05 compared to IAV-ISRIB and @ *p* < 0.05 compared to IAV–VC groups by ANOVA followed by Tukey’s multiple-comparison. Data are expressed as mean ± standard error of mean (SEM). **C)** Volcano plot highlighting differentially phosphorylated sites in IAV-VC compared to PBS-VC (adjusted p < 0.05, FC > 1.50 / < 0.666; eIF4G1 S1231 highlighted in purple, RPS6 S236/S240, S240, and T241 in green). **D)** Volcano plot highlighting differentially phosphorylated sites in IAV-GSK compared to IAV-VC (adjusted p < 0.05, FC > 1.50 / < 0.666; eIF4G1 S1231 highlighted in purple, RPS6 S236/S240, S240, and T241 in green). **E)** Quadrant plot of all phospho-sites plotted by their log_2_FC in comparisons of IAV vs PBS and IAV-GSK vs IAV-VC. Spearman ρ = −0.46 across all sites; 90% of infection-up sites (adjusted p < 0.05, FC > 1.50) moved downward under GSK treatment. **F)** Venn diagram highlighting GSK-mediated rescue candidates. (Infection-up: adjusted p < 0.05 and FC > 1.5 in IAV-VC vs PBS-VC. GSK-down: adjusted p < 0.05 and FC < 0.666 in IAV-GSK vs IAV-VC). **G)** Fisher exact tests showing enrichment of 3 canonical kinase motif classes within infection-induced sites relative to all identified S/T sites. The odds ratios are 1.27 for proline-directed (adjusted P = 0.11), 0.85 for acidic (adjusted P = 0.53) and 1.25 for basophilic (adjusted P = 0.16). **H)** Phosphorylation log2 fold change of upstream kinases (RPS6KB1, MAPK1), eIF4G1, and RPS6 for IAV-VC vs. PBS-VC (filled circles) and IAV-GSK vs. IAV-VC (open circles) (n = 3, mean ± SEM; dotted lines mark log2FC = +0.585 and −0.586, corresponding to FC = 1.50 and 0.666). **I)** Western blot showing RPS6 and eIF4G1 abundance across polyribosome fractions.

### PERK inhibition decreases pro-inflammatory cytokines in mouse tracheal epithelial cells

Before evaluating the effects of P-PERK inhibition in mouse models, we tested the PERK inhibitor in vitro using primary mouse tracheal epithelial cells (MTECs). To determine the half-maximal inhibitory concentration (IC_50_), MTECs were infected with PR8 virus and treated with increasing concentrations of GSK, following which cell lysates and supernatants were analyzed 48 hours post-infection. GSK treatment decreased IL-6 cytokine production at an IC_50_ of 2 μM (Figure 5A, S4A). Similarly, P-PERK significantly increased in the IAV group compared to PBS; and GSK treatment significantly decreased P-PERK (Figure 5B). P-PERK inhibition did not affect HA production in MTECs, which was also observed in a human cell line, (Figure 1A & 5B). IL-6 was significantly decreased in the supernatants with GSK treatment at the IC_50_ 2 μM concentration in IAV-infected cells compared to IAV-VC (Figure 5C). Viral titers were significantly higher in both IAV-VC and IAV-GSK groups than in the PBS groups (Figure 5D). These data show that PERK inhibition in MTECs decreased cytokine levels similar to human airway epithelial cells without affecting viral titers. The IC_50_ determined in MTECs was scaled to the surface area of lung tissue for in vivo treatment.

**Figure 5:**
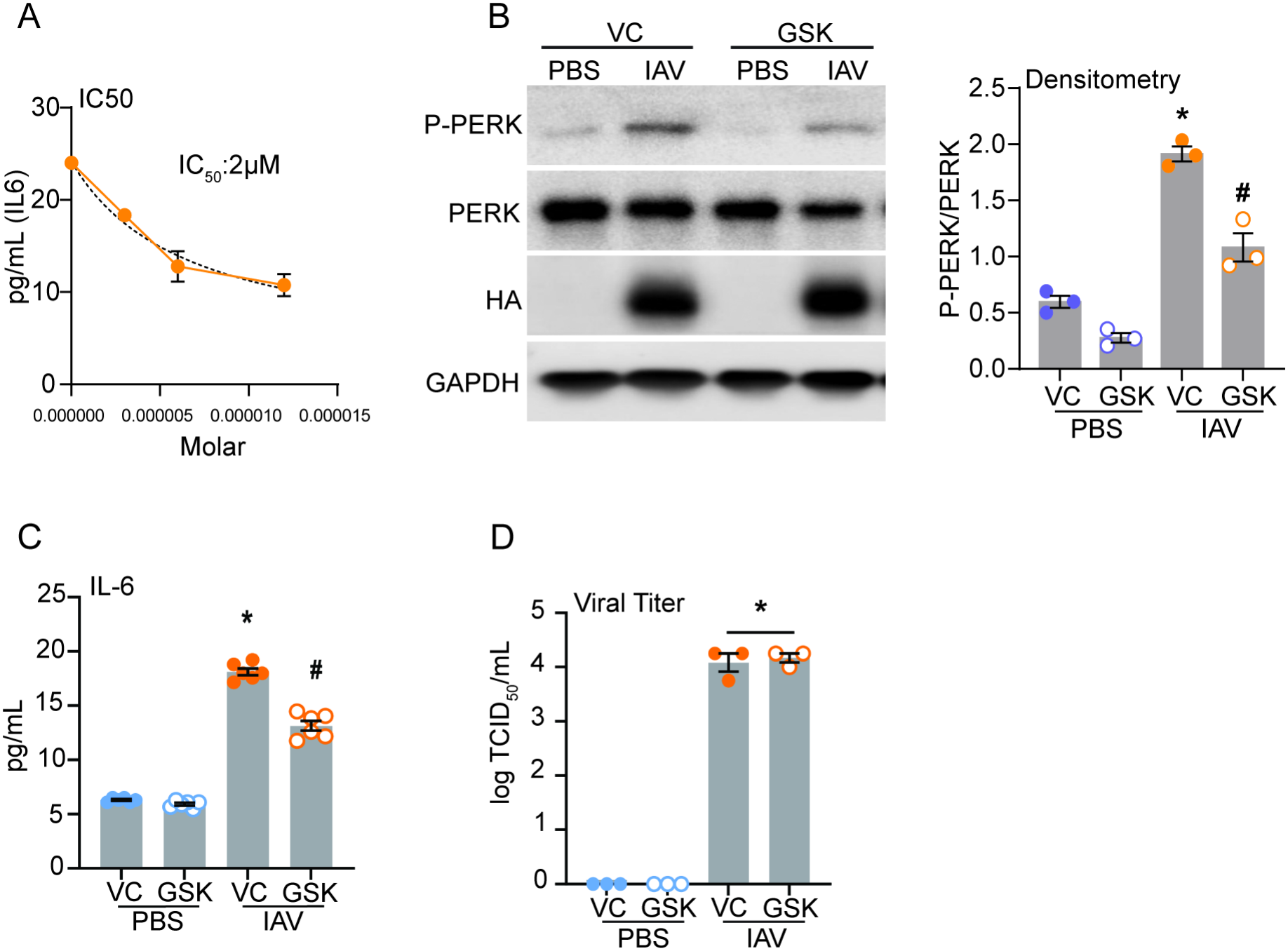
PERK inhibition decreases pro-inflammatory cytokines in mouse tracheal epithelial cells. **A)** IC_50_ dose curve of GSK2606414 in MTECs. **B)** Western blot analysis from cell lysates at 48 hours post-infection (left) and quantification of P-PERK using ImageJ (right). **C)** ELISA for IL-6 measured from supernatants (n=6). **D)** TCID_50_ assay measuring viral titers from cell culture supernatants (n=3). * *p* < 0.05 compared to PBS-VC groups, # *p* < 0.05 compared to IAV-VC by ANOVA followed by Tukey’s multiple-comparisons. Data are expressed as mean ± standard error of mean (SEM).

### Prophylactic treatment with GSK in PR8-infected mice increases lung injury

We have shown that P-PERK inhibition decreased cytokine production in HBEC3-KT and MTECs without affecting viral titer. To test whether P-PERK inhibition decreases cytokines and subsequent immune cell infiltrates during IAV infection in vivo, we infected C57BL/6NJ mice with either IAV or PBS control and treated with GSK or VC according to the schematic (Figure 6A). Whole-lung lysates showed a significant increase in P-PERK with IAV infection compared with PBS controls (Figure 6B). GSK treatment significantly decreased P-PERK in IAV-infected mice compared to IAV-VC mice (Figure 6B). In our in-vitro models, GSK treatment with IAV infection did not affect viral protein levels within the infected groups (Figure 1, 2, 5). However, the in vivo model showed a significant increase in IAV HA protein in the lung following GSK treatment compared to VC-treated mice (Figure 6B, S 5A). Analysis of the BAL fluid showed significantly increased infiltration of immune cells and cytokines in the IAV group compared to PBS controls (Figure 6C, 6D). Contrary to our hypothesis, GSK-treated IAV-infected mice showed a significant increase in inflammatory and immune cell infiltrates along with cytokines/chemokines compared to the IAV-VC group (Figure 6C, 6D). There was a significant decrease in eosinophils in the IAV-GSK group compared to IAV-VC group (Figure 6C). IAV-infected mice did not lose significant weight compared with PBS groups (Figure 6E). IAV-infected mice treated with GSK lost significant weight compared to the IAV-VC group without significant difference in their oxygen saturation levels (Figure 6E, 6F). Assessment of cell death and tissue injury showed significantly increased levels of lactate dehydrogenase (LDH), dead cell protease, and Osteopontin (SPP1) in the BAL fluid of IAV-infected mice treated with GSK compared to IAV-VC (Figure 6G, 6H, 6I). IFN-β levels measured from the BAL fluid were significantly elevated in the IAV-GSK group compared to the IAV-VC group (Figure 6J). Viral titers measured from BAL fluid showed a concordant increase in the IAV-GSK group compared to the IAV-VC group (Figure 6K). Lung HA protein level was also significantly elevated in the IAV-GSK group compared to IAV-VC (Figure 6B). Serum alanine transaminase (ALT) assay did not show significant increases due to IAV or GSK treatment, ruling out GSK-mediated liver toxicity (Figure S 5B). Circulating cytokines measured from the serum were also significantly elevated in the IAV-GSK group compared to IAV-VC (Figure S 5C). Prophylactic PERK inhibition was associated with increased viral protein burden in lung tissue and TCID_50_ contrasting with the results from our in vitro experiments. These data suggest that PERK phosphorylation is essential during early stages of infection, as its inhibition significantly increased tissue injury by impairing viral clearance. We then determined if therapeutic treatment of GSK could decrease cytokine production and lung injury.

**Figure 6:**
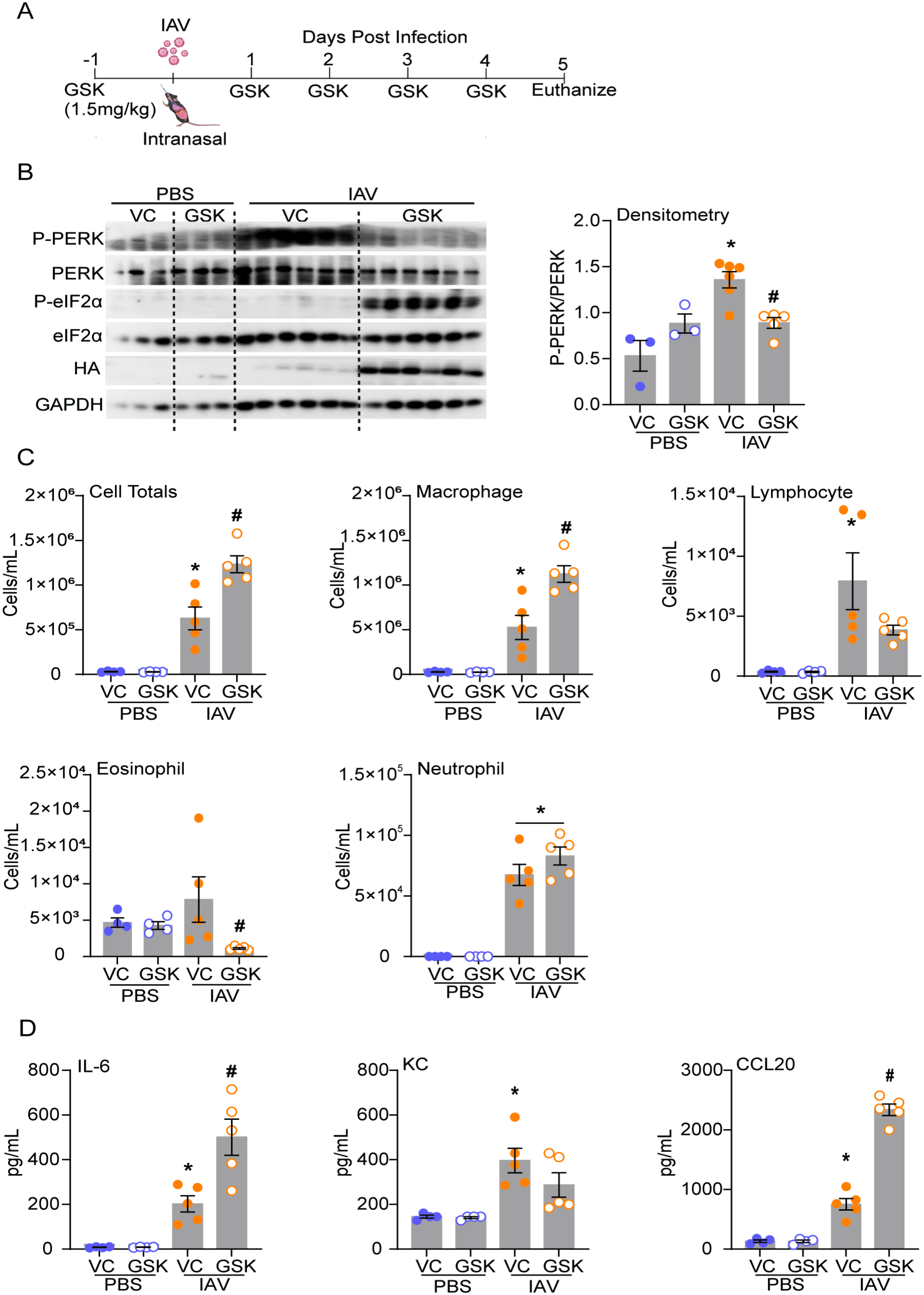
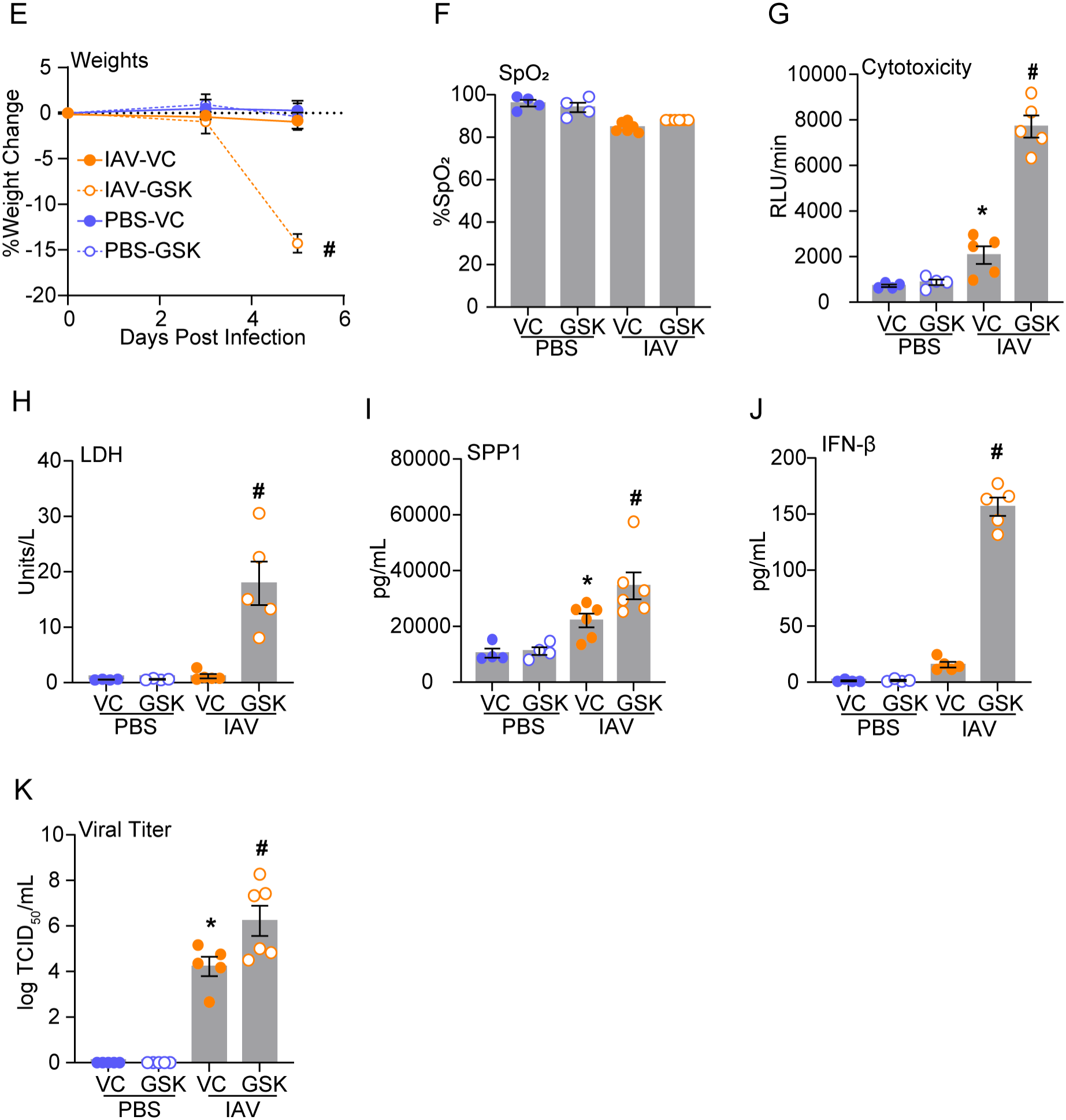
Prophylactic treatment with GSK in PR8-infected mice increases lung injury. **A)** Experimental design generated using BioRender. **B)** Western blot analysis of whole lung lysates (left) and P-PERK quantification (right). **C)** Analysis of inflammatory cells by flow cytometry from BALF (PBS n=4, IAV n=5) * *p* < 0.05 compared to PBS-VC group, # *p* < 0.05 compared to IAV-VC group by unpaired, two-tailed Welch’s *t*-test. Data are expressed as mean ± standard error of mean (SEM). **D)** Cytokines and chemokines measured from BALF using ELISA (PBS n=4, IAV n=5). **E)** Mean body weight of mice, represented as a percentage of original weight (PBS n=4, IAV n=5). **F)** Mean oxygen saturation measured from hind paws using pulse oximetry (PBS n=4, IAV n=5). **G)** Dead cell protease, **H)** LDH activity, and **I)** SPP1 measured from BALF (PBS n=4, IAV n=5). **J)** IFN-β levels measured from BALF using ELISA (PBS n=4, IAV n=5). **K)** TCID_50_ assay measuring viral burden from BALF (PBS n=4, IAV n=5). * *p* < 0.05 compared to PBS-VC group, # *p* < 0.05 compared to IAV-VC group by ANOVA followed by Tukey’s multiple-comparison. Data are expressed as mean ± standard error of mean (SEM).

### Therapeutic treatment with GSK in PR8-infected mice showed no change in lung injury

Here, two different strategies of therapeutic treatment in mice infected with PR8 were tested: (1) a short-term therapeutic treatment in which we started GSK treatment 2 days post-infection (dpi), as shown in the treatment strategy (Figure 7A), and (2) in which we initiated GSK treatment 10 dpi to target the remodeling phase following IAV-induced tissue injury, indicated by significant collagen deposition 15 dpi, as previously shown by our group(45) (Figure S 6A). Whole lung lysates showed significantly increased P-PERK signals in the IAV-VC group compared to the IAV-GSK group at 5 dpi (Figure 7B), whereas at 15 dpi, P-PERK was not significantly elevated in the IAV-VC group compared to IAV-GSK mice (Figure S 6B). Western blot analysis also showed a significant increase in IAV HA protein in the IAV-GSK-treated lung lysates compared to IAV-VC-treated mice at 5 dpi (Figure 7B, S 6C), but not at 15 dpi, (Figure S 6B). Therapeutic treatment with GSK in IAV-infected mice showed a significant increase in the total number of leukocytes contributed by macrophages, with no significant increase in IL-6 or KC compared to the IAV-VC group with both groups significantly increased compared to PBS-VC (Figure 7C, D). However, CCL20 was still significantly increased in the IAV-GSK group compared with the IAV-VC group at 5 dpi (Figure 7D). GSK treatment had no effect on immune cell infiltration or cytokines at 15 dpi compared to IAV-VC and was only significantly increased compared to PBS-VC (Figure S 6D, E). While IAV-infected mice treated with GSK still lost a significant amount of weight compared to IAV-VC mice at 5 dpi, there was no difference in their oxygen saturation levels (Figure 7E, 7F). Additionally, therapeutic GSK treatment of infected mice showed decreased weight loss (∼5%) compared with prophylactic GSK treatment (∼15%) (Figure 6E, 7E). IAV mice treated with VC or GSK after 10 dpi lost significant weight relative to their starting weight and regained their original weight by 15 dpi at the same rate, without any significant changes in oxygen saturation as well (Figure S 6F, 6G). Contrary to our prophylactic treatment, assessment of cell death and tissue injury in the 5 and 15 dpi therapeutic treatments did not show a significant increase in the levels of LDH and Osteopontin (SPP1) in the BALF of IAV-GSK mice compared to IAV-VC (Figure 7G, 7H) (Figure S 6H). While the injury markers were not significantly higher following GSK treatment with IAV infection, IFN-β was still significantly increased in mice infected with IAV-GSK compared to the IAV-VC group at 5 dpi (Figure 7I). This correlated with the significant increase in viral titers in BAL fluid and IAV HA protein in the lung lysates compared to IAV-VC-treated mice (Figure 7B, 7J). At 15 dpi, neither IFN-β nor viral titers could be detected in the BAL fluid using ELISA and TCID_50_, respectively (data not shown). These data suggest that even at 2 days post IAV infection, PERK phosphorylation plays a significant role in viral clearance. However, IAV-GSK mice in the therapeutic dosing regimens did not potentiate injury markers compared to the IAV-VC group.

**Figure 7:**
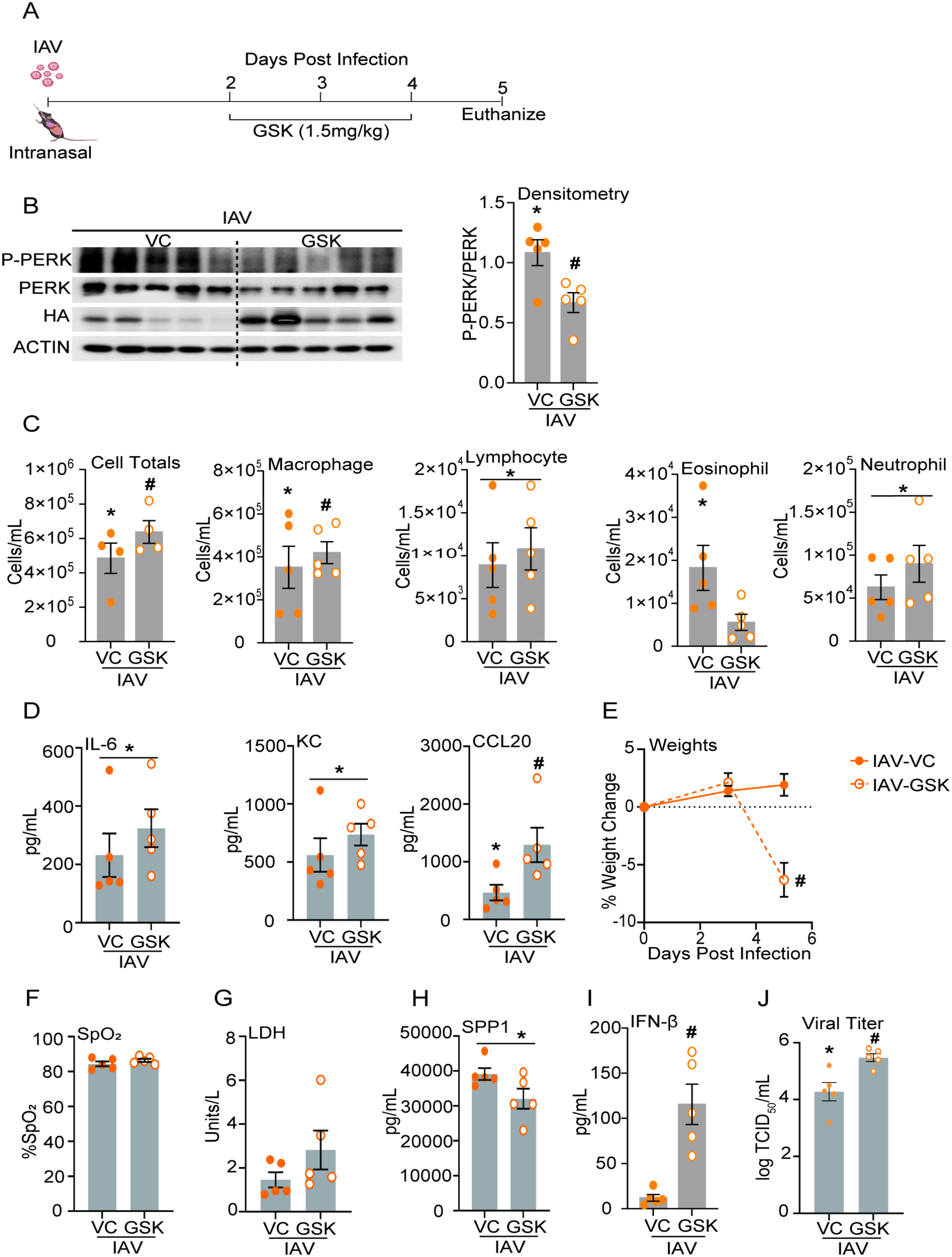
Therapeutic PERK inhibition increases viral burden without significantly increasing lung injury. **A)** Experimental design generated using BioRender. **B)** Western blot analysis of whole lung lysates (left) and quantification of P-PERK (right). **C)** Analysis of inflammatory cells by flow cytometry from BALF (n=5) * *p* < 0.05 compared to PBS-VC group, # *p* < 0.05 compared to IAV-VC group by unpaired, two-tailed Welch’s *t*-test. Data are expressed as mean ± standard error of mean (SEM). **D)** Cytokines and chemokines measured from BALF using ELISA (n=5). **E)** Mean body weight of mice, represented as a percentage of original weight. **F)** Mean oxygen saturation measured from hind paws using pulse oximetry. **G)** LDH activity, **H**) SPP1 measured from BALF and **I)** IFN-β measured from BALF. **J)** TCID_50_ assay measuring viral burden from BALF. * *p* < 0.05 compared to PBS-VC group, # *p* < 0.05 compared to IAV-VC group by ANOVA followed by Tukey’s multiple-comparison. Data are expressed as mean ± standard error of mean (SEM).

## Discussion

Influenza infection induced P-PERK and cytokines in human and mouse airway epithelial cells, whereas treatment with GSK2606414 decreased both, suggesting that a significant amount of IAV-induced cytokine production is associated with PERK phosphorylation. Polyribosome profiling revealed that these cytokines are translationally regulated, while phosphoproteomics revealed differential phosphorylation of eIF4G1 and RPS6 following PERK inhibition. Although our primary goal was to determine whether PERK inhibition decreased influenza-induced lung injury in mice, we observed detrimental effects of prophylactic GSK treatment and no substantial advantage of therapeutic treatment.

Influenza infection triggers extensive ER remodeling and stress in epithelial cells (7, 13), thereby activating the unfolded protein response (UPR) (7, 8), which regulates cell survival and death through IRE1α, ATF6, and PERK. In other viral infection models, PERK inhibition decreased cytokine production (22), and PERK overexpression alone increased it, suggesting a role for PERK in cytokine responses (21). It remains unclear whether PERK similarly regulates cytokine production during influenza infection and, if so, through which mechanisms. PERK phosphorylation shuts off translation of 5’ capped mRNA through P-eIF2α at Ser^51^ while allowing selective translation of ATF4 mRNA (28). Whether cytokine production follows a similar stress-adaptive translation during influenza infection is not clear.

Our findings with GSK2606414 in human and mouse airway epithelial cells provide evidence of decreased IL-6, IL-8 and CCL20 production during influenza infection without affecting cytokine mRNA abundance, suggesting an important role for translational regulation. Additionally, GSK treatment did not affect viral titers and only modestly lowered viral protein levels (FC = 0.82–0.86 for NP, PA, and HA; none passing the FC < 0.666 threshold). Protein kinase R (PKR) and PERK share structural similarities in their kinase domains, including a conserved activation loop (46), and PKR inhibition decreases type I interferons and increases IAV titers (47). Because neither IFN-β nor viral titers changed with GSK in vitro, we propose that GSK, at the concentration used, did not cross-react with PKR.

Cytokine/chemokine mRNA were not decreased by P-PERK inhibition, suggesting translational regulation. Polyribosome data showed significantly less cytokine mRNAs engaged in active translation with GSK treatment during infection. While our initial assumption pointed towards translational regulation under P-eIF2α, GSK treatment contrastingly increased eIF2α phosphorylation during IAV infection. Although inhibition of P-eIF2α using ISRIB also decreased cytokine production, the decrease was ∼2-fold lower with GSK treatment, indicating that the decrease in cytokines was more significant with P-PERK inhibition compared to P-eIF2α inhibition.

Various eIFs can modulate translation under cellular stress (39, 40, 48). Phosphoproteomics identified increased phosphorylation of eIF4G1 (Ser^1231^) and RPS6 (Ser^236^, Ser^240^ and Thr^241^) during IAV infection, which was significantly reduced with PERK inhibition without changes in protein levels. EIF4G1, a scaffolding protein that recruits the ribosomal subunits (38, 49), is phosphorylated by upstream kinases including MAPK, ERK/2, CdK1, mTORC1, and PI3K (50, 51), which are specific to its three major phosphorylation sites (Ser^1147^, Ser^1187^, and Ser^1231^) (52, 53). RPS6 is phosphorylated by S6K1/S6K2, which like eIF4G1, lie downstream of ERK1/2 and mTORC1 (43), at Ser^240^ (54). Although RPS6KB1 (Ser447) and MAPK1 (Tyr187) phosphorylation increased upon IAV infection, none of these canonical upstream kinases’ phosphorylation significantly decreased with GSK, suggesting that PERK is responsible. The functional consequence of eIF4G1 and RPS6 phosphorylation at specific sites remain undetermined, but both are believed to affect translation: eIF4G1 phosphorylation at Ser^1232^ decreases cap-dependent protein synthesis and RNA association (41, 55, 56), whereas phosphorylation at Ser^1147^ but not Ser^1231^ is associated with cap-dependent translation (57), and RPS6 phosphorylation at Ser^240^ is associated with mTORC1 activation and merely marks active translation (42). Together, this suggests that translation during IAV infection, including cytokines, might be cap-independent. Although we show differential association of eIF4G1 and RPS6 in polyribosome fractions, we did not examine their interaction or colocalization nor manipulate them to measure similar changes in cytokine/chemokine concentration as observed with PERK inhibition.

Infected epithelial cells and resident macrophages produce cytokines and chemokines to direct infiltrating immune cells such as monocytes and neutrophils (58, 59), and anti-viral cytokines such as interferon beta and gamma activate IFN-stimulated genes to clear the virus (47). Contrary to our in vitro studies, prophylactic GSK treatment in mice was detrimental: IAV-GSK mice showed significantly increased injury markers, including SPP1, with increased viral hemagglutinin in lung lysates and concordant BAL fluid viral titers, suggesting that P-PERK inhibition in the acute phase of infection sustains the virus, leading to increased IFN-β and tissue damage. Conversely, protective effects of PERK inhibition with AMG PERK44 have been reported in MERS-coronavirus-infected mice (20). Therapeutic GSK inhibited P-PERK and increased immune cell infiltration, CCL20 secretion, and viral titers but did not cause similar tissues damage seen with prophylactic treatment. Our group has observed detrimental effects of inhibiting UPR chaperones at acute time points following IAV infection (45), with ER stress and injury markers like LDH and SPP1 peaking at 10 days post-infection (45). We therefore hypothesized that GSK treatment after the initial response phase, starting 10 days post-infection, could be beneficial, as the ER is still aiding in tissue remodeling. However, in contrast to our previous studies, therapeutic GSK treatment was neither beneficial nor detrimental. Taken together, these data suggest that PERK is required for viral clearance during early infection. The contrast between our in vivo and in vitro results may reflect the in vitro system’s restriction to epithelial-intrinsic responses, whereas in vivo models incorporate immune cell recruitment and viral clearance. We also cannot rule out the possible beneficial effects of epithelial-specific PERK knockdown in mice.

Our in vivo conclusions rest on a single pharmacologic agent, GSK2606414, with known RIPK1 activity, and cannot exclude a RIPK1 contribution. We did not measure RIPK1 activation or necroptotic signaling (60). RIPK1 inhibition is anti-inflammatory and tissue-protective in many models (61), the opposite of the increased inflammation and injury we observed; however, loss of RIPK1 has been reported to enhance IAV replication which we observed in vivo (62). Moreover, the protective effect of PERK inhibition in MERS-coronavirus infection was obtained with AMG PERK44, a chemotype with greater PERK selectivity, raising the possibility that compound chemistry contributes to the divergence between studies (20),(63). Distinguishing these possibilities will require a selective RIPK1 inhibitor, a PERK-selective chemotype, or epithelial-specific PERK deletion.

## Methods

### Virus

Influenza virus A/Puerto Rico/8/1934 H1N1 (PR8) used in this study was purchased from AVS Bio (Cat# 10100374; Lot# 4XP240412).

### Cells

Human Bronchial Epithelial cells were purchased from ATCC and expanded in DMEM F12 media with growth factors like BPE, EGF, transferrin, and insulin. When 80% confluent, cells were plated at 4×10^5^ cells / 35 mm dish and allowed to attach overnight in 2 mL media. The next day, cells were pretreated with 1.66 μM GSK2606414 in starvation media (DMEM F12 media devoid of growth factors) for 2 hr prior to PR8 infection. The cells were infected with an MOI (multiplicity of infection) of 2.5 in 1 mL of starvation media for 6 hours at 37⁰C, after which the wells were rinsed with 1X PBS and replaced with starvation media containing 1.66 μM of the inhibitor. Depending on the time of harvest, cells were lysed for protein isolation in lysis buffer (20 mM Tris HCl (pH 7.5), 150 mM NaCl, 0.5% NP-40, 10% glycerol, protease inhibitor cocktail (Sigma-Aldrich, P8340), and phosphatase inhibitor cocktails 1 and 2 (Sigma-Aldrich, P5726, P0044). TRI reagent was used for RNA extraction for qPCR analysis. Supernatants were collected for cytokine measurement and TCID_50_ Assay.

### Treatments and Techniques

GSK2606414, a potent PERK inhibitor, was purchased from Cayman Chemical Company. The compound was reconstituted at 10mg/mL in DMSO as mentioned in the product sheet. HBEC3-KT and MTECs were treated with 1.66 μM and 2 μM dose of GSK, respectively. HBEC3-KTs were treated with 1 μM of trans-ISRIB, following the strategy described for GSK. PERK knockdown was achieved using *EIF2AK3* SMART pool siRNA purchased from Horizon Discovery. HBEC3-KT cells were infected with PR8 virus 48 hours post *EIF2AK3* knockdown.

### ELISA

Cell culture supernatants, BAL fluid from mice, and serum were used to measure cytokine secretion. Proteins isolated using the buffers described above were used to measure intracellular cytokine levels. Immunoassays were performed according to the manufacturer’s instructions. Optical densities were interpolated to the respective concentrations of protein standards provided by the manufacturer. For cell lysate and lung tissue ELISA, intracellular measurements were normalized to the weight of tissue/cell (pg/mg).

### RT-qPCR

Cells were harvested in TRI-Reagent and RNA was isolated using manufacturer’s manual. Isolated RNA was calculated for 1 μg using a NanoDrop spectrophotometer and was converted to cDNA (Promega). Synthesized cDNA was used to perform RT-qPCR using SYBR green PCR Master Mix (Bio-Rad) as previously described (64). Gene expression values were normalized to the geometric mean of housekeeping genes (*GAPDH*, *PP1,* and *β-ACTIN*). Assays were performed using primers sequences in list of products Table.

### Western Blotting and Densitometry

Cell lysates were centrifuged to pellet and remove cell debris. Protein quantification was performed on the supernatant using DC protein Assay (Bio-Rad, 5000116). 25-30 μg of protein was mixed with 1X loading buffer with dithiothreitol (DTT) and resolved in 10% SDS-PAGE overnight at 35V. The following day, the SDS-PAGE gel was electroblotted on an Immune-Blot PVDF membrane (Millipore) for 1 hour at 100V. Prior to incubating blots with respective primary antibodies, they were blocked in blocking buffer (0.5% bovine serum albumin in 1X Tris-buffered saline with 0.002% Tween) for 30 minutes at room temperature. Primary antibodies (Table 1) were diluted according to the manufacturer’s instructions in blocking buffer and incubated with the blots overnight at 4⁰C on a rocker. Western blots were quantified based on densitometry using image J software (NIH, https://imagej.nih.gov/ij/).

**Table 1.**
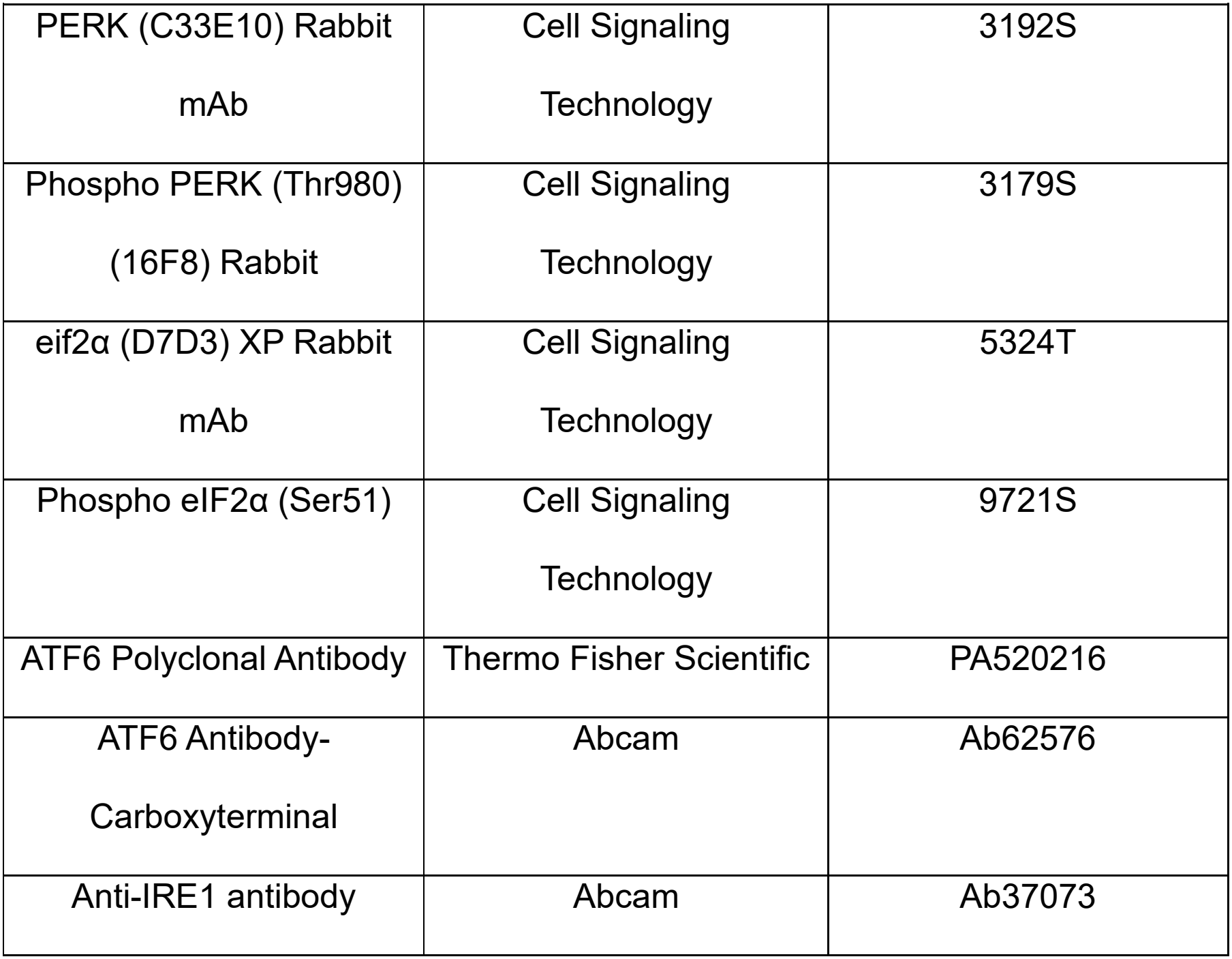
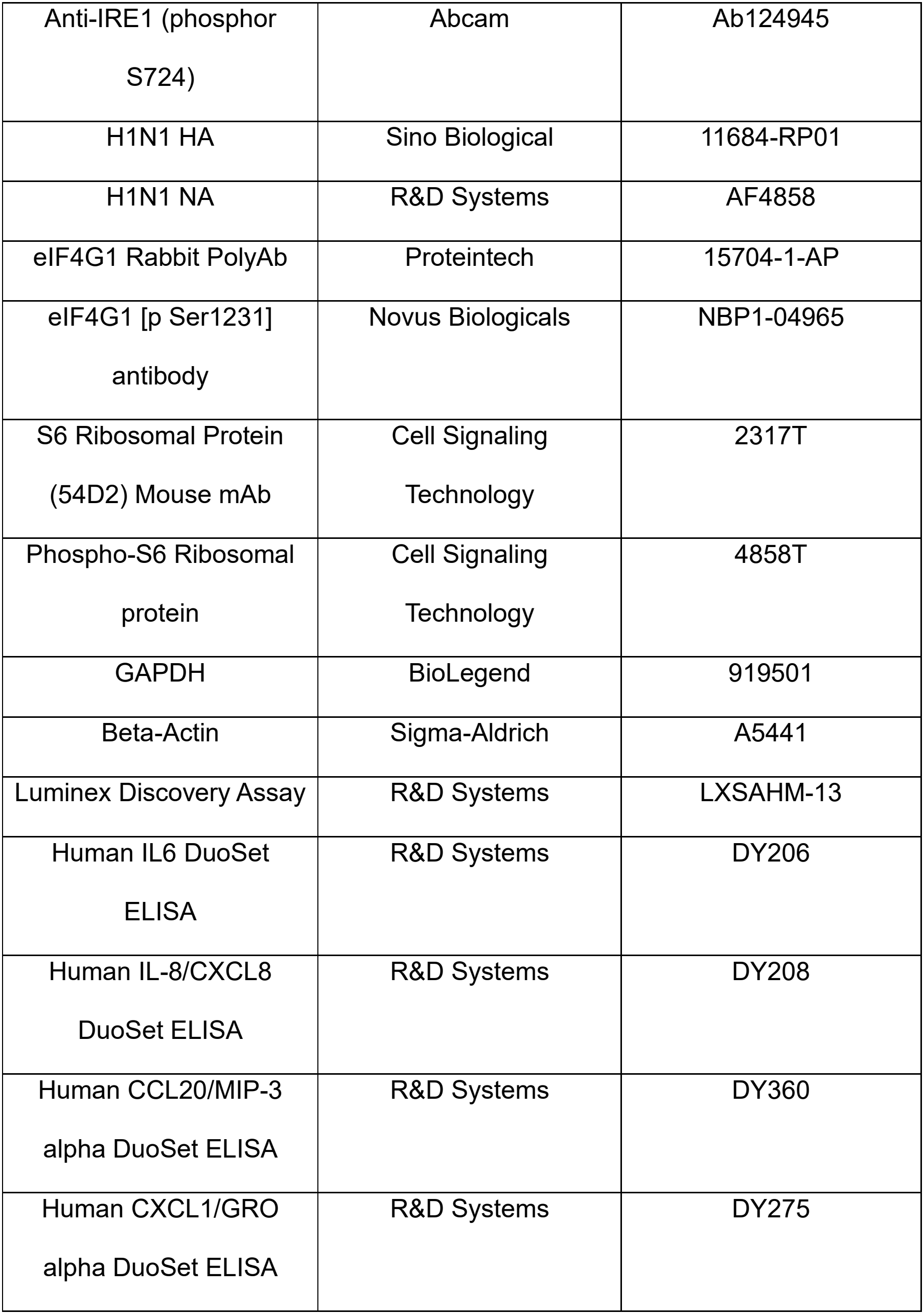
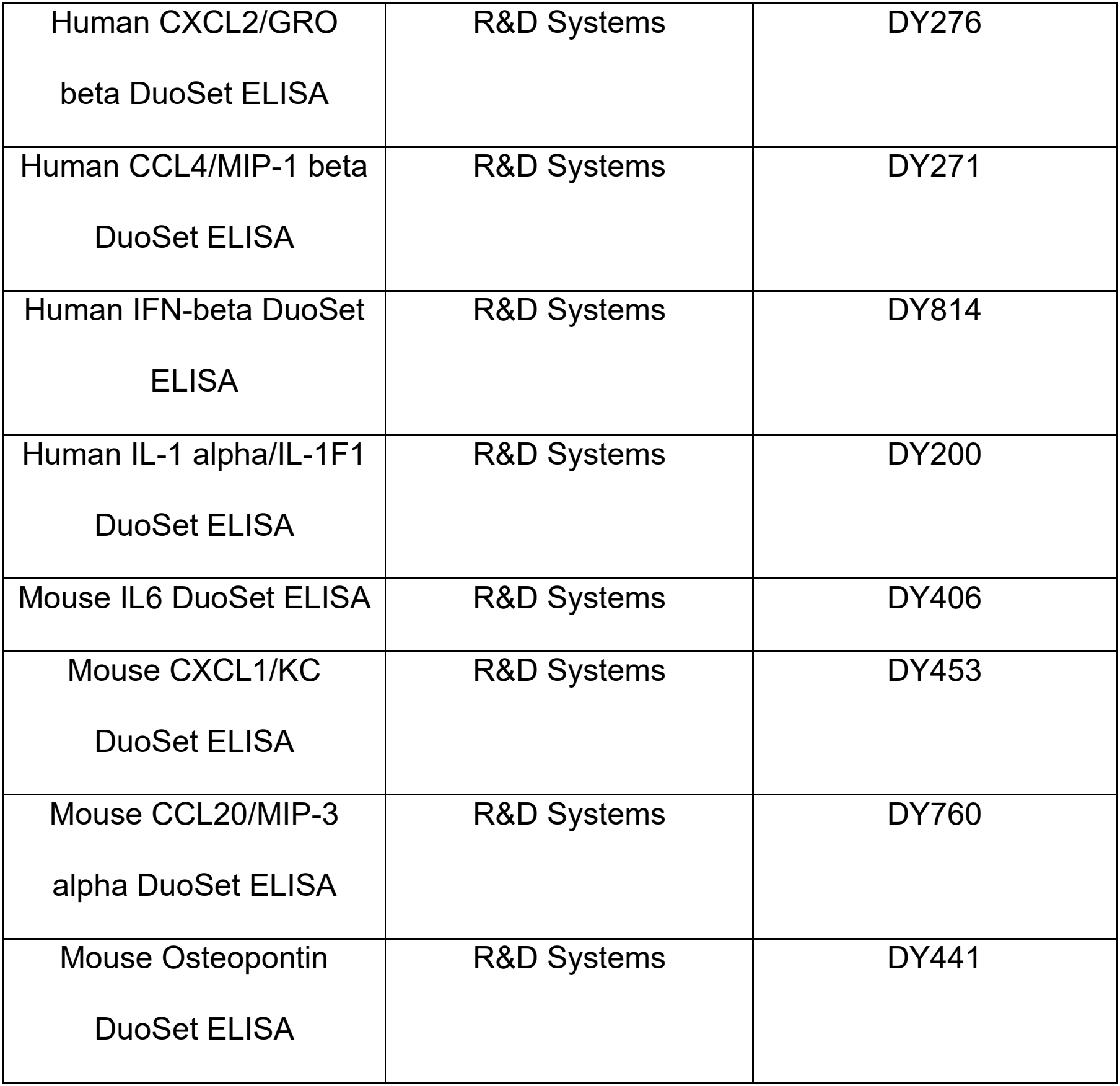
Antibodies.

**Table 2.** Reagents and Chemicals.

|  |  |  |
|---|---|---|
| DMEM/F-12, HEPES | Gibco | 11330032 |
| Bovine Pituitary Extract (BPE) | Gibco | 13028014 |
| Cholera Toxin | List Biological Laboratories | 100B |
| Human Recombinant EGF | MilliporeSigma | 324831 |
| Human Recombinant Insuliin | Roche | 11376497001 |
| Transferrin | R&D Systems | 2914-HT-100MG |
| Dexamethasone | Sigma-Aldrich | D2915-100MG |
| Bovine Serum Albumin | Sigma-Aldrich | A8412 |
| DMEM/F12, HEPES, no phenol red | Gibco | 11039021 |
| Trans-ISRIB | Cayman Chemical Company | 16258 |
| Acrylamide: National | National Diagnostics | Ec-890 |
| N,N,N’,N’-Tetramethylethylene | Sigma-Aldrich | T7024 |
| 10X Tris Glycine SDS | Fisher Scientific | BP13414 |
| Tris Buffered Saline, 10X | Fisher Scientific | BP24711 |
| Trizma Base | Sigma-Aldrich | T1503 |
| Glycine | Sigma-Aldrich | G8898 |
| Bovine Serum Albumin, Fraction V, Heat shock treated | Fisher Scientific | BP1600-100 |
| GSK2606414 | Cayman Chemical Company | 17376 |
| Lysis Buffer (pH 7.5) |  |  |
| Tris-HCL (40mM) | Fisher Scientific | BP153 |
| Glycerol (20%) | Sigma-Aldrich | G5516 |
| NaCl (300mM) | Fisher Scientific | BP358-212 |
| NP-40 (1%) | Sigma-Aldrich | I3021 |

**Table 3.**
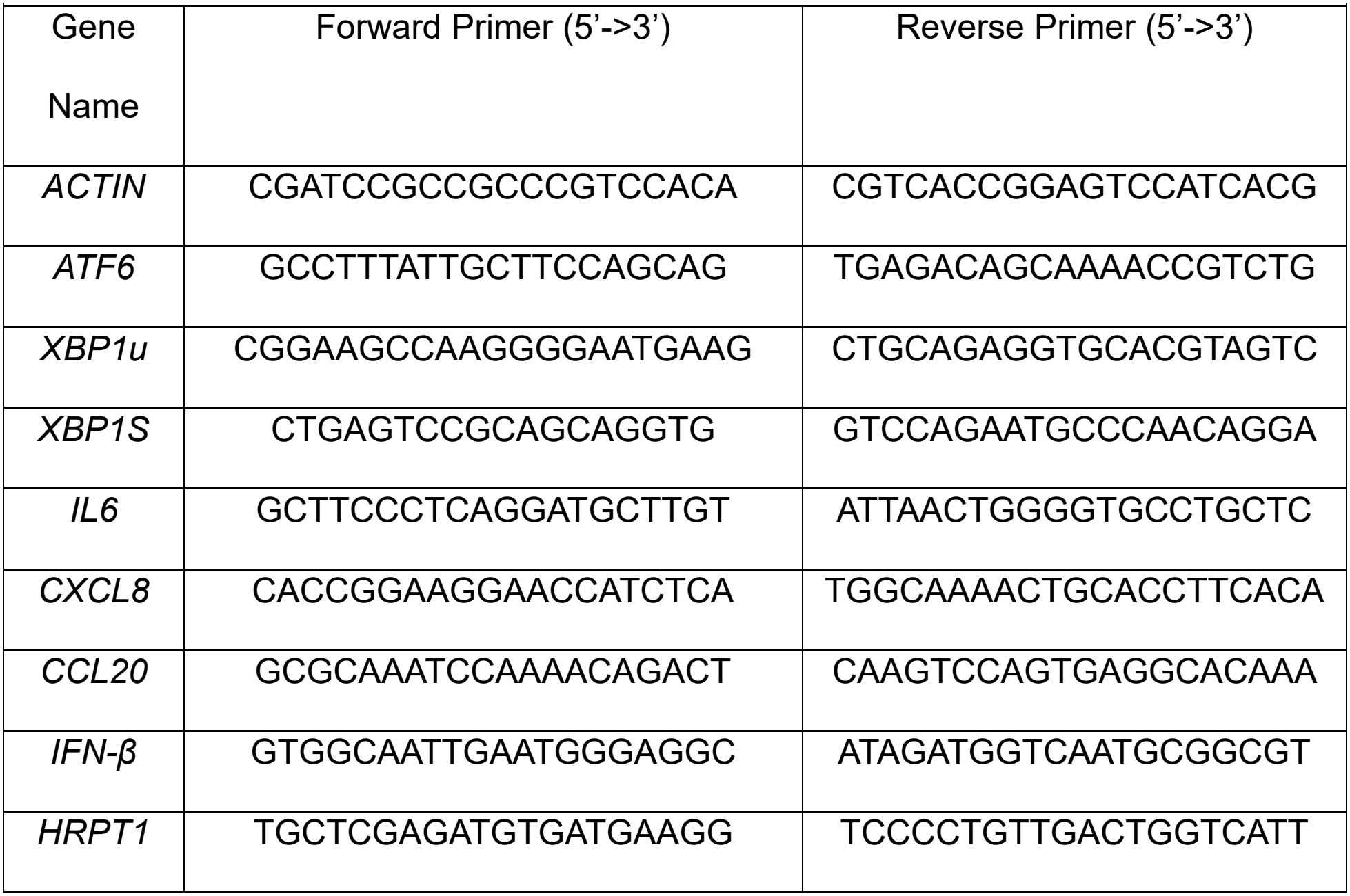
Primer Sequences.

### Polyribosome Profiling

HBEC3-KT cells were cultured in a 10cm dish at a density of approximately 3×10^6^ cells/dish. Cells were infected according to the methods described above. 24 hours post-infection, the cells were pretreated with 100 μg/mL of cycloheximide for 10 minutes. Subsequently, cells were washed with 10 ml of 1X PBS containing 100 μg/mL of cycloheximide 3 times. Prior to lysis, cells were scraped off the plate and centrifuged. The cell pellet was lysed with a polyribosome lysis buffer (30) for 10 minutes, then centrifuged to remove cell debris. Quantified lysates with the same OD values were layered on top of sucrose density gradients (10-50%). The gradient was ultracentrifuged at 40000 RPM (285000xg) for 90 minutes at 4⁰C using Beckman coulter SWTi-40 rotor. Following ultracentrifugation, the gradients were separated according to their densities and treated with equal volume of Tri-reagent. RNA was isolated using Phenol-Chloroform method and washed with ethanol. Isolated RNA was reconstituted in RNAse/DNAse-free water and quantified using aa NanoDrop spectrophotometer. Quantified RNA in each fraction was used for RT-qPCR analysis as described above. The abundance of mRNA transcripts in each fraction was determined as previously described in (30, 65).

### TCID_50_ Assay

Cell culture supernatants and mouse BAL fluid were used as samples to measure viral titers. A 10-fold serial dilution was prepared for each sample in serum-free DMEM. One hundred μL of each dilution was added to each well of a 96-well plate covered by a monolayer of MDCK cells in 6 replicates. The plates with the virus were incubated at in a 37⁰C incubator for 72 hours. Cells were then stained and fixed with 1% crystal violet in formaldehyde at room temperature for 1-2 hours. Based on monolayer clearance, wells were categorized as cytopathic effect-positive or cytopathic effect-negative. 50% tissue culture infective dose was calculated using the Reed-Muench method (66).

### Phosphoproteomics

#### Sample preparation and trypsin digestion

Proteins were denatured by diluting each sample 1:1 in 2x lysis buffer composed of 10% SDS in 100 mM triethylammonium bicarbonate (TEAB). Denatured proteins were then reduced with 5 mM tris (2-carboxyethyl) phosphine and alkylated with 20 mM iodoacetamide in isopropanol. Phosphoric acid was added to each sample to a final concentration of ∼2.5% to prepare proteins for in-solution digestion using the ProtiFi S-trap protocol. Proteins were captured on S-trap spin columns after being acidified and further diluted using a binding buffer composed of 100 mM TEAB in 90% methanol. After several washing steps, trypsin was added to each spin column, followed by a 2-hour incubation at 47°C. Following enzymatic digestion, peptides were eluted using three different elution buffers in sequence: 50 mM TEAB in water, 0.2% formic acid (FA), and 50% acetonitrile (ACN). Trypic peptides were quantified using a colorimetric peptide assay (Pierce),), and the samples were balanced to 95 µg each.

### TMT labeling and fractionation for total protein profiling and phosphoproteomics

Isobaric labeling and fractionation were performed according to the manufacturer’s protocol (Thermo Fisher Scientific). Dried peptides from each of the 12 samples were resuspended in 100 mM TEAB. Each of the 0.5mg TMTpro reagents was dissolved in 20 µL of anhydrous acetonitrile and added to each sample, followed by a one-hour incubation. Successful labeling was verified by mass spectrometry and database searches, and on average >99% of the peptides were labeled across all samples. The samples were quenched by adding 5% hydroxylamine and combined. Fifty µg of the combined TMT-labeled peptides were separated into 8 fractions using a high-pH reversed-phase spin column (Thermo Fisher Scientific) for total protein profiling. The remaining unfractionated TMT-labeled peptides (∼ 1 mg) were subjected to high-pH reversed-phase chromatography and then enriched for phosphopeptides.

### High-pH reversed-phase chromatography and phosphopeptide enrichment

The TMT-labeled peptides (∼1 mg) were separated on a Shimadzu high-performance liquid chromatography system (Shimadzu 20AD/AT controlled by CBM 20A). Peptides were manually injected (Rheodyne 7725i: 3 separate 20-μlμl injections) and separated on a Waters Xbridge C18 2.1 x 150 mm column by a gradient of an increasing concentration of acetonitrile buffered at pH 10 at 0.2 mL/min (Buffer A: 5 mM ammonium formate and Buffer B: 90% ACN 10 mM ammonium formate) over 75 min (0-5 min: 0% B; 5-9 min: 5 – 11% B; 9 – 45 min: 11 - 25 %B, 45 –– 60 min: 25 – 40% B; 60 – 65 min: 40 - 70% B; 65 – 70 min: 70% B). After 70 min, the percentage of solvent B returned to 0 in 1 min, and the column was equilibrated for 4 min. Peak elution was monitored at 214 nm with a SPD-20AV detector. Fifteen fractions of 1 mL were collected every 5 min with a FRC-10A fraction collector. The collected fractions were acidified to prevent phosphopeptide degradation, and the same fractions were then combined from the three separate HPLC runs. Based on the UV absorbance trace, fractions 4 and 5 were further combined into 1 fraction, and the same for fractions 12 to 14, resulting in 10 fractions of similar peptide abundance. Fractions were dried down, resuspended, and acidified for phosphopeptide enrichment using the High-Select™ Fe-NTA phosphopeptide enrichment spin kit (A32992, Thermo Fisher).

### Nanoflow ultrahigh-performance liquid chromatography mass spectrometry

Both total protein fractions and phosphopeptide-enriched fractions were resuspended in a solution of 2.5% acetonitrile and 2.5% FA prior to chromatographic separation and mass spectrometry analysis on an Orbitrap Eclipse mass spectrometer coupled to an EASY-nLC 1200 (Thermo Scientific, Waltham, MA, USA). Peptides were trapped on an Acclaim PepMap^TM^ 100 column (75 µm x 2 cm, C18, 3 µm, 100A) and separated through a DNV PepMap Neo column (75 µm x 50 cm; C18, 2 µm, 100A) at a flow rate of 200 nL/min using a mobile phase mixture of two solvents (A: 0.1% FA and B: 80% ACN/0.1% FA). Peptides were introduced to the mass spectrometer via an EASY-Spray source with a spray voltage of 2200 V and an ion transfer tube temperature of 275°C. The total protein fractions were separated with a gradient of 5-25% B over 110 minutes, 25-40% B over 25 minutes, 40-95% B over 25 minutes, followed by a hold at 95% B and a hold at 5% B. The phosphopeptide enriched fractions were separated with a gradient of 5-25% B over 110 minutes, 25-40% B over 10 minutes, 40-95% B over 10 minutes, followed by a hold at 95% B and a hold at 5% B. Mass spectrometry data was acquired using data-dependent acquisition mode with a cycle time of 3 seconds for both sets of fractions and dynamic exclusion was enabled (exclude isotopes: on; exclusion duration: 45 sec; charge states = 2-6). TMT-specific Synchronous Precursor Selection (SPS) was used to acquire mass spectrometry data for the total protein set. Survey scans (MS1) were acquired from 400 m/z to 1400 *m/z* at 120,000 resolution, and data-dependent collision-induced dissociation tandem mass spectrometry (MS2) scans were acquired on the quadrupole-isolated ions in the ion trap with a normalized collision energy of 28% and an isolation width of 0.7 *m/z*. Real-Time Search (RTS) was used to trigger MS3 scans with static TMTpro and carbamidomethylation modifications, a *Homo sapiens* FASTA database (UP000005640), and an Influenza A FASTA database (H1N1 PR8) UP000009255) downloaded from Uniprot in 2025. MS3 was performed using quadrupole isolation with isolation widths of 0.7 and 3 Da for MS1 and MS2, respectively, and a nominal collision energy of 65%. The product ions from MS3 were scanned from *m/z* 100 – 500 in the Orbitrap with a resolution of 50,000. The precursor fit window was set toto 1.2, and the fit threshold toto 50%. For the phosphopeptide samples enriched from HPLC fractions, changes to the acquisition method included survey scans captured at 60,000 resolution, and MS/MS scans collected at 30,000 resolution with the TurboTMT data acquisition feature and a normalized collision energy of 38%. No SPS or RTS was used for this set, and the reporter ions were quantified at the MS2 level.

### Database search

The 26 files (total protein and phosphoenrichement fractions) containing raw data generated from each chromatographic run were imported into Proteome Discoverer 3.1 (Thermo Fisher Scientific). Tandem mass spectra were searched using the SEQUEST node in the Processing workflow against a *Homo sapiens* UP000005640 FASTA database and an Influenza A (H1N1 PR8) UP000009255 FASTA database downloaded from Uniprot. Search parameters included specifying full trypsin enzymatic activity and setting static modifications on cysteines (+57.021 Da: carbamidomethyl), N-termini (+304.2071 Da: TMTpro), and lysine residues (+304.2071 Da: TMTpro), and dynamic modifications on serine, threonine, and tyrosine residues (+79.9663 Da: phosphorylation). The Percolator node was added to the processing workflow to set the false discovery rate to < 1%. For the total protein profiling experiment, quantification was performed at the MS3 level with a co-isolation threshold of 75% and a mass tolerance of 10 ppm at the MS1 level and 0.6 Da at the MS2 level. For the TMT phosphoproteomics experiment, quantification was performed at the MS2 level with a co-isolation threshold of 50% and a mass tolerance of 10 ppm for MS1, with a 0.02 Da setting at MS2. Quan value corrections were applied according to the product spreadsheet (lot #: AA401310).

### Phosphoproteomic and total proteomic data analysis

Phosphosite positions were taken from the Proteome Discoverer master-protein modification annotations (21,167 phosphorylated peptide isoforms out of 29,757 total peptide isoforms, of which 15,409 carried assigned master-protein site positions mapping to 12,522 unique phosphosites or multi-site combinations). For phosphosites represented by multiple peptide isoforms (2,274 sites), rather than averaging across isoforms—which gives noisy, low-PSM missed-cleavage peptides equal weight to well-quantified peptides—each site was uniformly represented across the dataset by the single quantified peptide isoform (at least four quantified reporter channels across the 12-plex) with the highest number of peptide-spectrum matches (# PSMs). Ties in PSM count (199 sites) were broken by selecting the isoform with the fewest missed cleavages (preferring fully tryptic peptides with 0 missed cleavages), followed by the highest Sequest HT XCorr score. Site-level TMT reporter abundances were log2 transformed and median centered by sample. Sites with at least two quantified replicates in each group of a contrast (8,462 sites for IAV-VC vs PBS-IAV and 8,461 for IAV-GSK vs IAV-VC) were tested with an empirical Bayes moderated t-test on the reporter abundances, implemented in Python following limma, and p-values were adjusted by the Benjamini-Hochberg method. Sites passing both Benjamini-Hochberg adjusted p < 0.05 and fold change > 1.50 (log2FC > 0.585) or < 0.666 (log2FC < −0.586) were considered differentially phosphorylated. Rescue candidates were sites with increased phosphorylation in IAV-VC vs PBS-VC (fold change > 1.50) and decreased phosphorylation in IAV-GSK vs IAV-VC (fold change < 0.666) (both adjusted p < 0.05). For motif analysis, proline-directed (proline at +1), acidic (D/E at +1 to +3) and basophilic (R/K at −3 or −2) classes were assigned from the ±7 residue window in the UniProt sequence, and infection-induced S/T sites (adjusted p < 0.05, fold change > 1.50; n = 316 S/T residues across 315 sites) were compared with all identified S/T sites (n = 13,095) by Fisher’s exact test with Bonferroni correction across the three classes. For comparison, the statistics reported by Proteome Discoverer identified 19 phosphopeptide isoforms with adjusted p < 0.05 for IAV-GSK vs IAV-VC (17 decreased and 2 increased). For the 18 of these with assigned site positions, the direction of change matched the analysis above, and 14 were among the 110 sites passing adjusted p < 0.05 (11 among the 72 sites also passing the fold change > 1.50 / < 0.666 threshold) identified here. Total proteome master-protein abundances (6,885 quantified proteins out of 7,267 high-confidence master proteins) were analyzed using the identical normalization (log2 transformation and per-sample median centering), empirical Bayes moderated t-test, Benjamini-Hochberg FDR correction, and significance thresholds (adjusted p < 0.05, fold change > 1.50 or < 0.666). Data availability: **Project Name:** PERK Supports Cytokine Translation in Airway Epithelial cells but is required to limit Influenza A Virus burden and Lung Injury In Vivo. **Project accession:** PXD088518. **Project DOI:** 10.6019/PXD088518.

### Mice

All animal experiments were conducted in accordance with the recommendations outlined in the *Guide for the Care and Use of Laboratory Animals* and received approval from the Institutional Animal Care and Use Committee (IACUC) at the University of Vermont (protocol no. PROTO202000102). Approximately 12-week-old C57BL/6NJ mice (Jackson Laboratory) were used for the experiments. Mice were intranasally inoculated with 1000 plaque-forming units (PFU) per mouse of influenza A/Puerto Rico/8/1934 (H1N1; PR8) virus (AVS Bio; Cat. No. 10100374) or PBS. At the designated experimental endpoints, mice were euthanized, and tissues and biological samples were collected for downstream analyses. Bronchoalveolar lavage fluid (BALF) was obtained for total and differential cell counts and protein quantification, while serum was collected for protein analysis. The right upper lung lobe was reserved for collagen quantification. The remaining portions of the right lung lobes were used for Western blotting, ELISA, and RT-qPCR analyses. The left lung was collected for histological examination.

### Flow cytometry for cell differentials

Bronchoalveolar lavage fluid (BALF) was obtained by instilling 1 mL of PBS into the lungs through a tracheal cannula, followed by fluid recovery. Red blood cells were removed using RBC lysis buffer (BioLegend; Cat. No. 420301), and the remaining cells were collected by centrifugation and resuspended in cell staining buffer (BioLegend; Cat. No. 420201). To minimize nonspecific antibody binding, cells were pre-incubated with TruStain FcX PLUS (BioLegend; Cat. No. 156640) before antibody staining.

For immunophenotyping by flow cytometry, cells were divided into two groups and stained with separate antibody panels. The first panel included antibodies against CD45 (PerCP-Cy5.5; BioLegend; Cat. No. 147706) to identify leukocytes, CD14 (FITC; BioLegend; Cat. No. 123308) for macrophage identification, Siglec-F (APC; BioLegend; Cat. No. 155507) for eosinophil identification, and Ly6G (PE; BioLegend; Cat. No. 127607) for neutrophil identification. The second panel consisted of antibodies against CD45 (PerCP-Cy5.5; BioLegend; Cat. No. 147706), CD14 (FITC; BioLegend; Cat. No. 123308), CD19 (PE; BioLegend; Cat. No. 152407) for B cells, and CD3 (APC; BioLegend; Cat. No. 100236) for T cells.

Flow cytometric acquisition was performed using a Guava easyCyte flow cytometer (Luminex Corporation), and the resulting data were processed using GuavaSoft software (Luminex Corporation). A stringent gating strategy incorporating CD45 staining and forward- and side-scatter characteristics was applied to exclude cellular debris and aggregates. Macrophages and eosinophils were distinguished based on CD14 and Siglec-F expression, with CD14⁺/Siglec-F⁻ cells classified as macrophages and Siglec-F⁺/CD14⁻ cells classified as eosinophils. Total leukocytes were identified based on CD45 expression. Differential cell populations were quantified using both positively and negatively stained populations (Figure S5).

As an alternative approach, total BALF cell numbers were determined manually using a hemocytometer. Differential cell populations were subsequently assessed by hematoxylin and eosin staining using the HEMA3 staining kit (Fisher Scientific) on cytospin preparations generated with a Cytospin centrifuge (Fisher Scientific; Cat. No. 22-030-410).

### Oxygen Saturation (SpO2 Measurements

Blood oxygen saturation was measured one day prior to infection and again on the day of tissue collection. Mice were lightly anesthetized with isoflurane delivered through a nose cone and maintained on a heating pad set to 37°C throughout the procedure. The pulse-oximeter sensor was attached to the hind limb of each mouse, and oxygen saturation measurements were monitored for several minutes. Values were recorded once the readings reached a stable plateau. Blood oxygen saturation (SpO₂) was assessed using a Mouse Pulse-Oximeter (Kent Scientific; PhysioSuite).

### Lactate dehydrogenase Assay

Lactate dehydrogenase (LDH) activity in the BAL fluid was determined using a colorimetric assay (Sigma-Aldrich; Cat. No. MAK066), following the manufacturer’s instructions. The assay quantified NADH generation from NAD⁺, with absorbance measured at 450 nm.

### Dead Cell Protease Assay

Cell death-associated protease activity in bronchoalveolar lavage fluid (BALF) was quantified using an AAF-aminoluciferin-based luminescence assay (Promega; Cat. No. G9290). Luminescence was measured following enzymatic cleavage of the substrate and release of aminoluciferin.

## Author contributions

MR: Conceptualization, data acquisition and curation, data analysis, mouse sample collection, phosphoproteomics, and original manuscript draft. JW: Mouse sample collection, TCID_50_ Assay, oxygen saturation measurement, and manuscript edits. A K: Mouse sample collection, oxygen saturation measurements, manuscript edits. Z L: In-vitro sample collection, ELISA, RT-qPCR and analysis. M E P: Luminex Assay, critical reading, manuscript edits. Z F M: Mouse sample collection. Y J-H: Critical reading, manuscript edits, support with reagents and other resources. Y W L: mass spectrometry (phosphoproteomics), analysis and methods. S C-G: mass spectrometry (phosphoproteomics) data acquisition, analysis and methods. J F A: Influenza model and critical reading. R T C: Phosphoproteomics data analysis, figure generation and methods (Phosphoproteomic analysis). A R K: Phosphoproteomic data analysis, figure generation, methods (phosphoproteomic analysis). A G J: Initial proteomics analysis, conceptualization and manuscript edits. VA: Conceptualization; funding acquisition investigation; methodology; project administration; manuscript editins.

