## Supplemental Data for "PERK Supports Cytokine Translation in Airway Epithelial cells but is required to limit Influenza A Virus burden and Lung Injury In Vivo"

*Corresponding author

### Supplementary Material

Supplementary Figure S1: Inhibition of PERK phosphorylation decreases pro-inflammatory cytokine release during IAV infection.

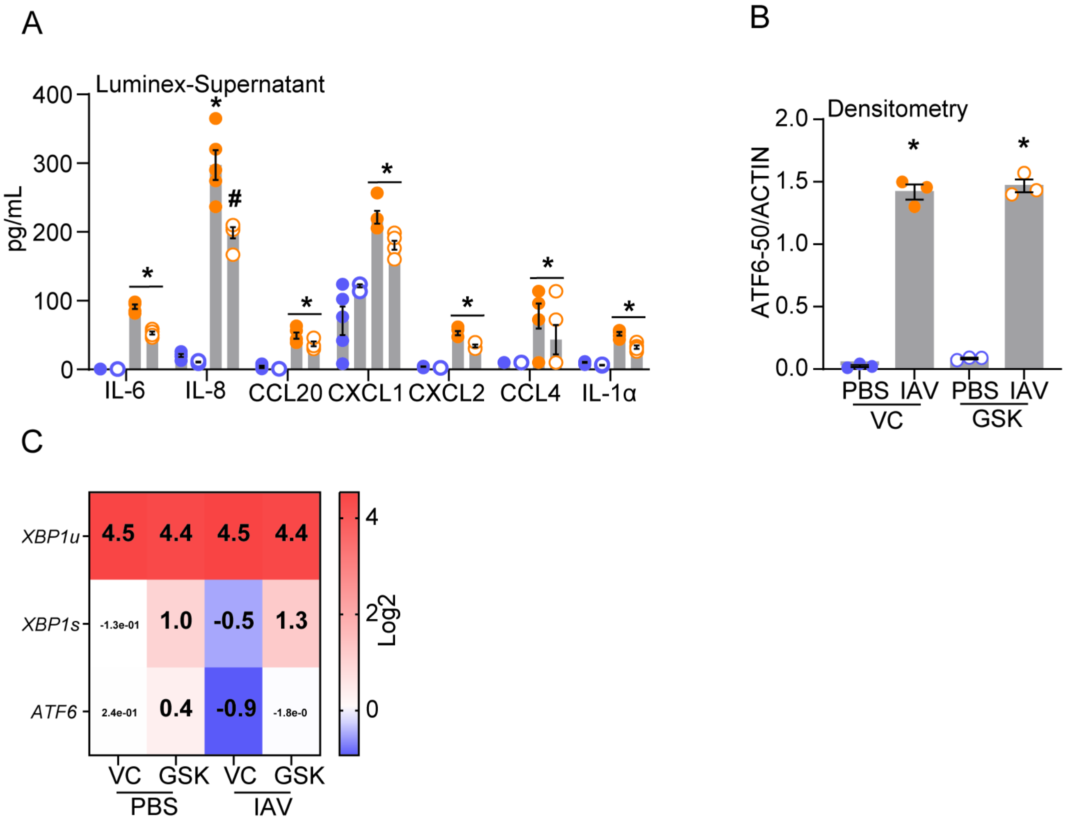


**Figure S1: A)** Cytokine and chemokines measured from cell culture supernatants 24 hours post infection using ELISA. **B)** Quantification of ATF6-50 expression from Figure1 A. **C)** RT-qPCR of UPR markers measured from lysates at 48 hpi (n=3). * $p < 0.05$ compared to PBS-VC group, # $p < 0.05$ compared to IAV-VC group by ANOVA followed by Tukey’s multiple-comparison. Data are expressed as mean ± standard error of mean (SEM).

### Supplementary Figure S2: PERK knockdown decreases pro-inflammatory cytokine release during IAV infection.

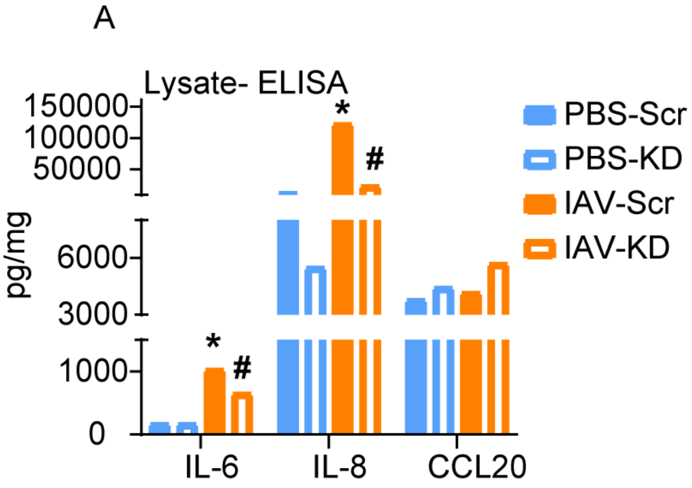


**Figure S2: A)** Quantification of cytokines/chemokines from lysates using ELISA.

* $p < 0.05$ compared to PBS-Scr group, # $p < 0.05$ compared to IAV-Scr group by ANOVA followed by Tukey’s multiple-comparison. Data are expressed as mean ± standard error of mean (SEM).

### Supplementary Figure S3: Phosphoproteomics identifies eukaryotic translation initiation factors (eIFs) and RPS6 as downstream effectors of P-PERK inhibition.

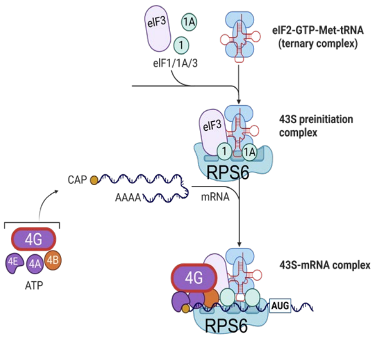


B

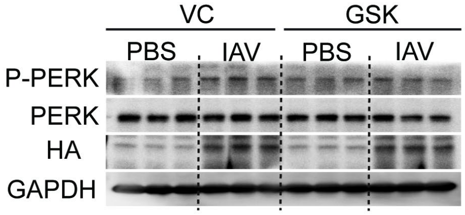


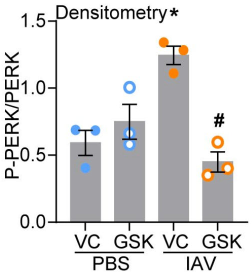


C

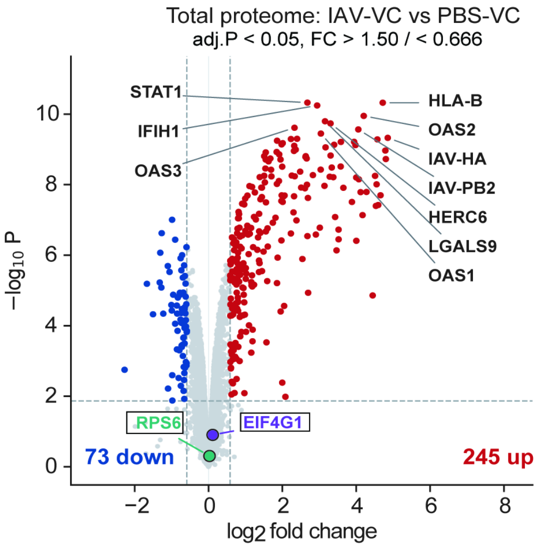


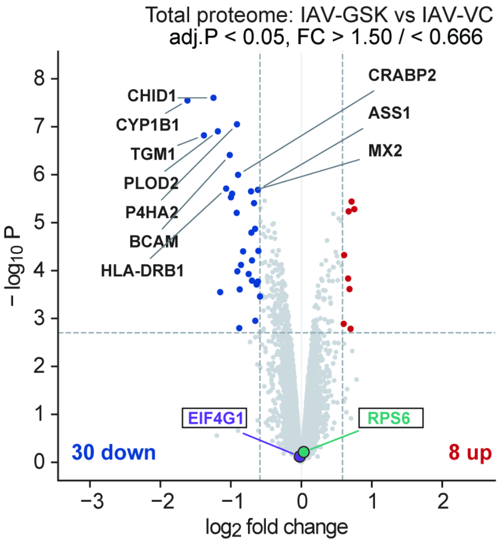


D

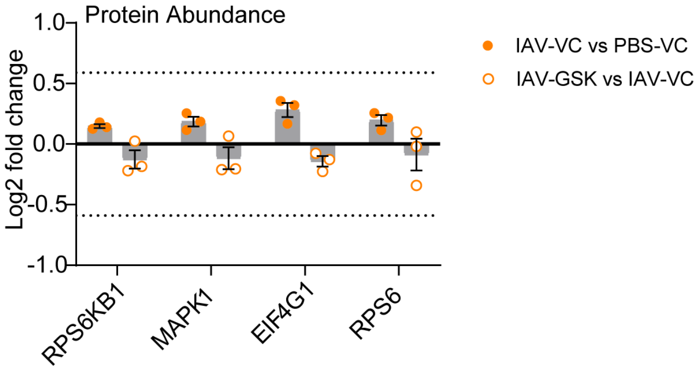

**Figure S3: A)** Schematic showing the process of eukaryotic translation initiation generated using BioRender. **B)** Western blot analysis from cell lysates used for phosphoproteomic analysis (left) and quantification of P-PERK expression using ImageJ. **C)** Volcano plot showing differential expression of the total proteome in the IAV group compared to the PBS group (left) and the IAV-GSK group compared to the IAV-VC group (right) (n=3) (moderated t-test, Benjamini-Hochberg adjusted $p < 0.05$, fold change > 1.50 / < 0.666; unchanged total eIF4G1 highlighted in purple and RPS6 in green). **D)** Total protein log2 fold change of upstream kinases (RPS6KB1, MAPK1), eIF4G1, and RPS6 (n=3; dotted lines indicate FC > 1.50 / < 0.666). Data are expressed as mean ± standard error of mean (SEM).

### Supplementary Figure S4: PERK inhibition decreases pro-inflammatory cytokines in mouse tracheal epithelial cells.

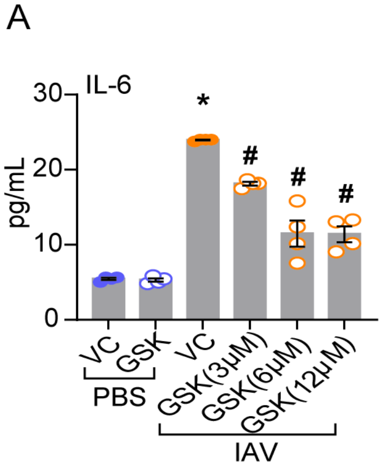



**Figure S4: A)** Measurement of IL-6 abundance in supernatants of MTECs infected with PR8 and treated with different doses of GSK (n=4). * $p < 0.05$ compared to IAV-VC groups, # $p < 0.05$ compared to IAV-VC by ANOVA followed by Tukey’s multiple-comparison. Data are expressed as mean ± standard error of mean (SEM).

### Supplementary Figure S5: Prophylactic treatment with GSK in PR8-infected mice increases lung injury.

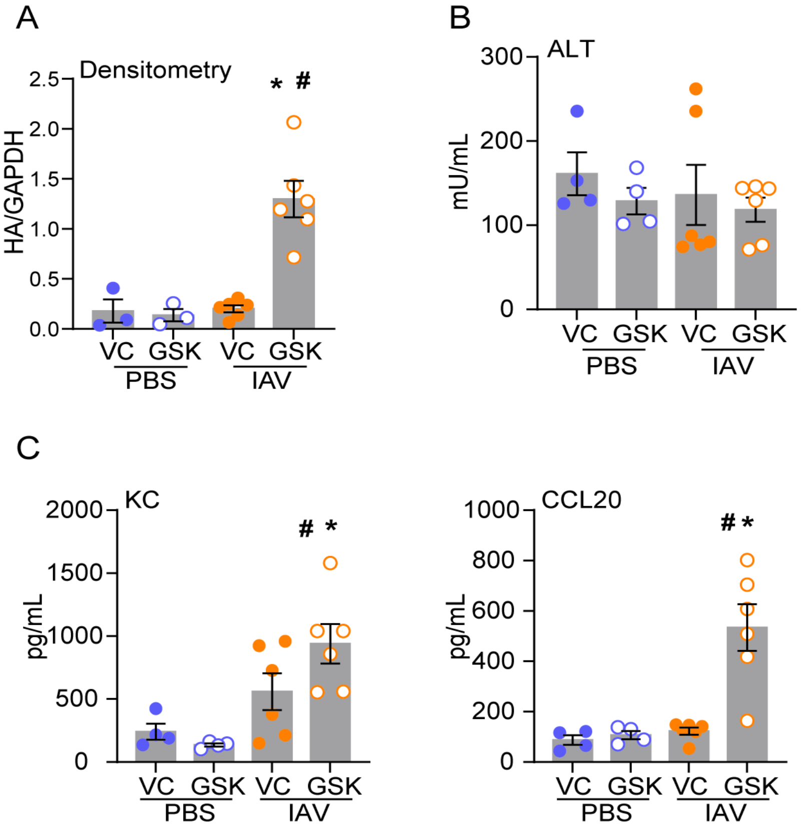


**Figure S5: A)** Quantification of HA expression from western blot using ImageJ (PBS n=3; IAV n=6). **B)** ALT measured from Serum (PBS n=3; IAV n=6). **C)** Circulating KC and CCL20 measured from serum using ELISA (PBS n=3; IAV n=6). * $p < 0.05$ compared to PBS-VC, # $p < 0.05$ compared to IAV-VC groups by ANOVA followed by Tukey’s multiple-comparison. Data are expressed as mean ± standard error of mean (SEM).

### Supplementary Figure S6: Therapeutic GSK treatment following IAV infection does not alter lung injury.

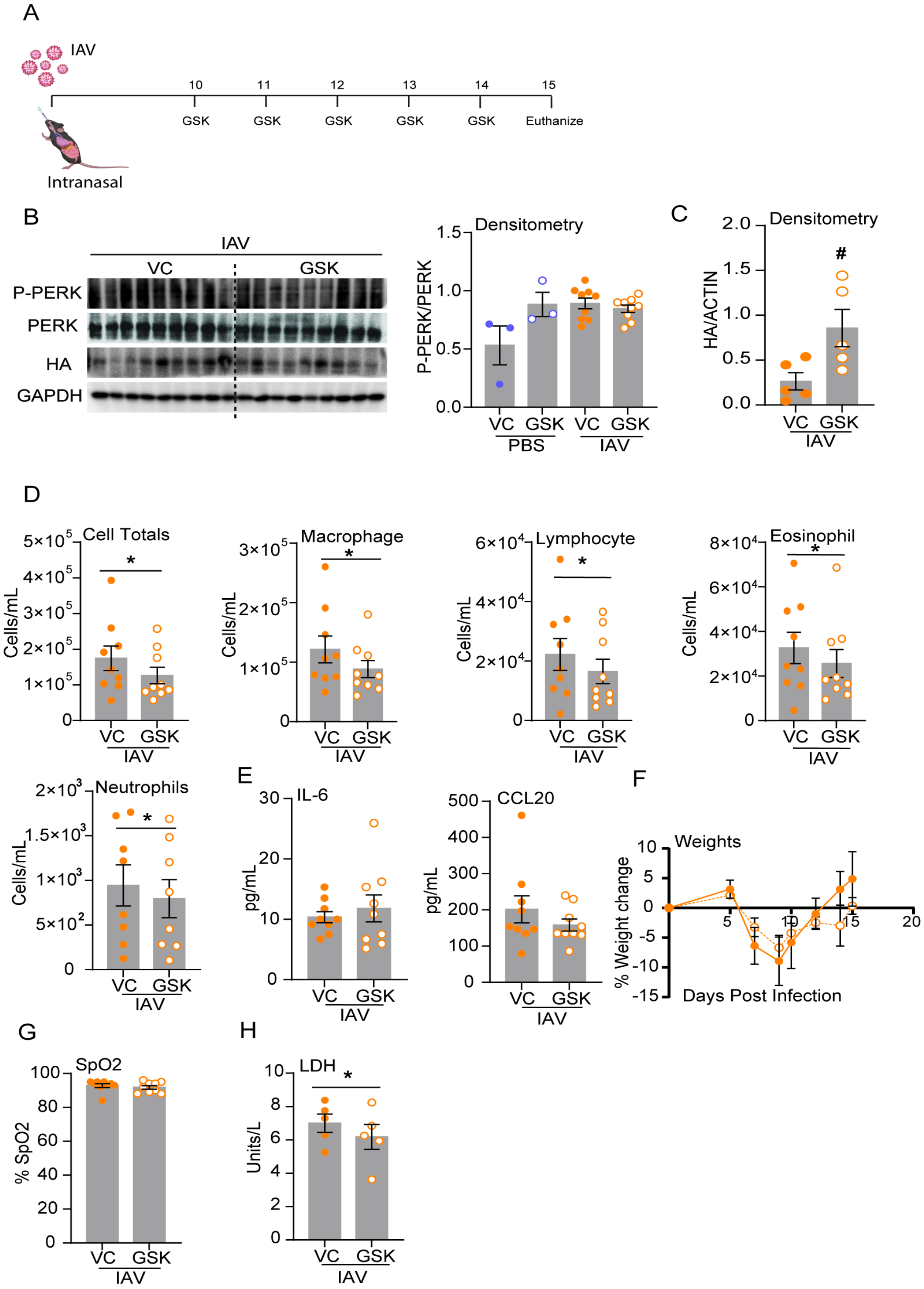

**Figure S6: A)** Experimental design generated using BioRender. **B)** Western blot analysis of whole lung lysates (left) and quantification of P-PERK (right). **C**) Quantification of HA expression from Western blot assay using ImageJ (n=5). **D)** Analysis of inflammatory cells by flow cytometry from BALF (n=9) * $p < 0.05$ compared to PBS-VC group by unpaired, two-tailed Welch’s *t*-test. **E)** Cytokines and chemokines measured from BALF using ELISA (n=9). **F)** Mean body weight of mice represented as a percentage of original weight. **G)** Mean oxygen saturation measured from hind paws using pulse oximetry. **H)** LDH activity measured from BALF. * $p < 0.05$ compared to the PBS-VC group, # $p < 0.05$ compared to the IAV-VC group by ANOVA followed by Tukey’s multiple-comparison. Data are expressed as mean ± standard error of mean (SEM).

### Supplementary Figure S7- Unedited images of Western blots

#### Figure 1: A

**P-PERK**

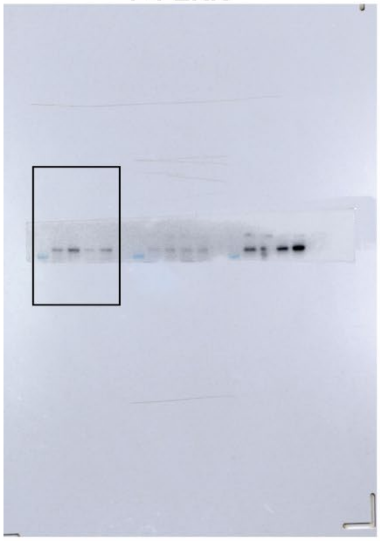

**PERK**

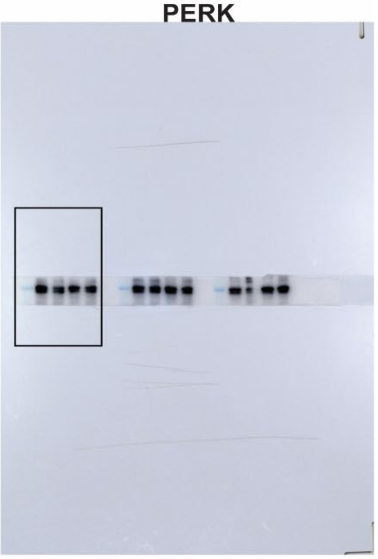

**HA**

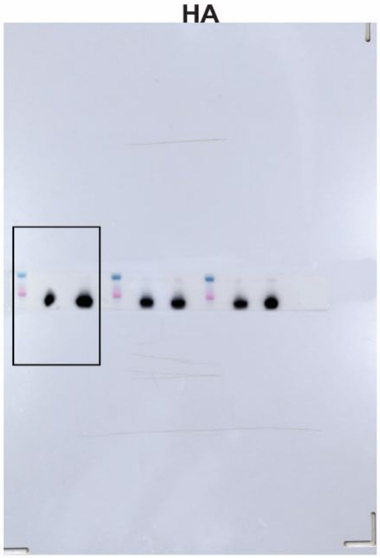

**ATF6-50**

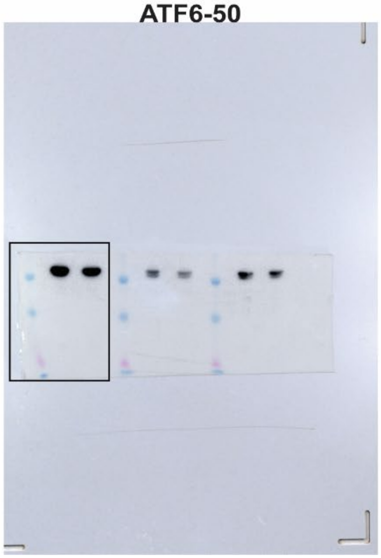

**ACTIN**

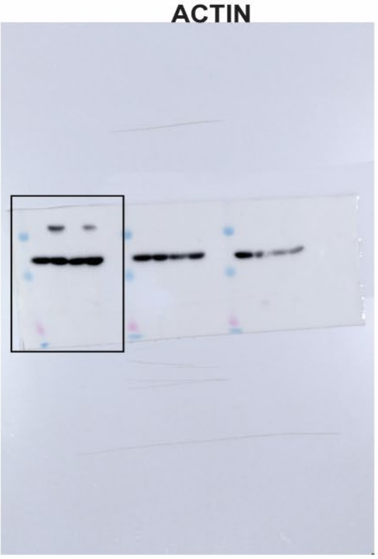

### Figure 2: A

**P-PERK**

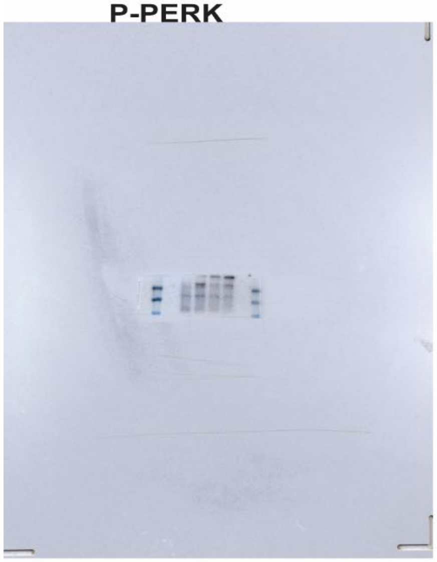

**PERK**

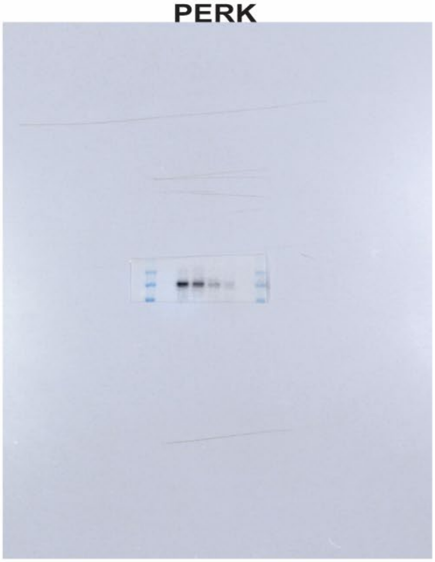

**HA**

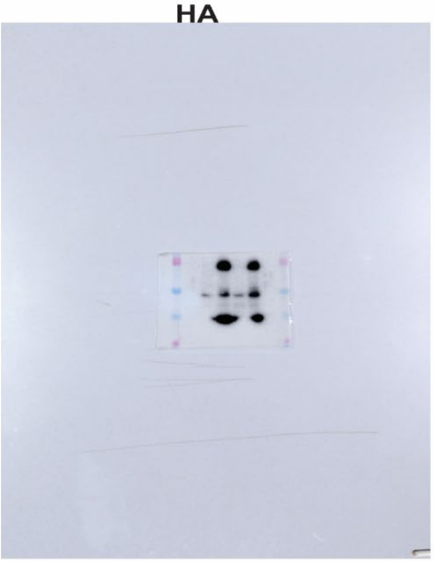

**P-eIF2α**

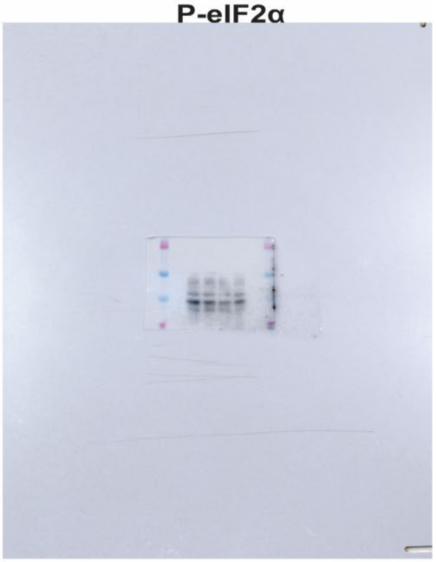

**eIF2α**

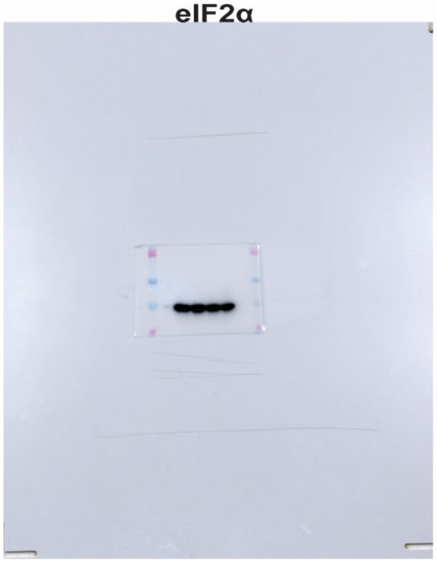

**ACTIN**

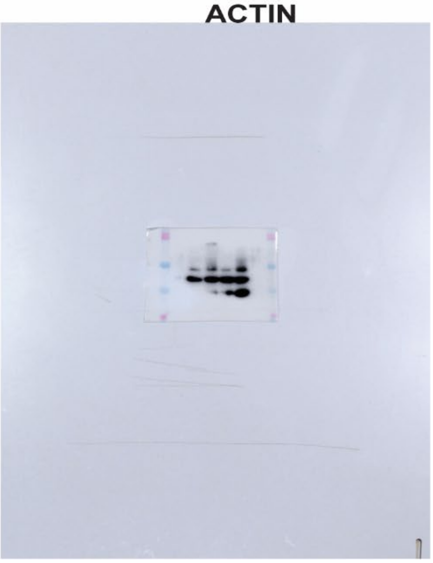

### Figure 3: B

**RPS6**

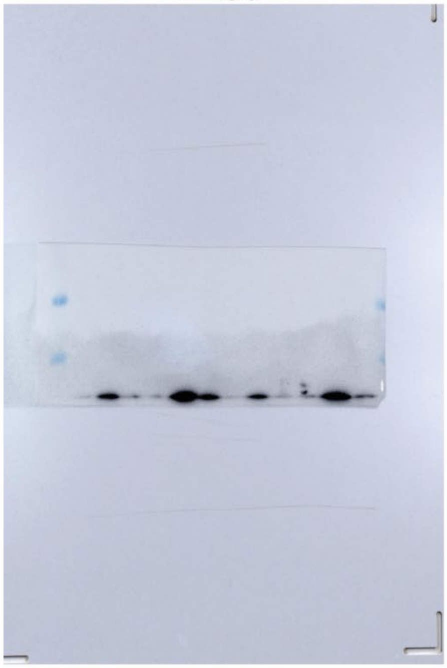

### Figure 4: A

**P-eIF2α**

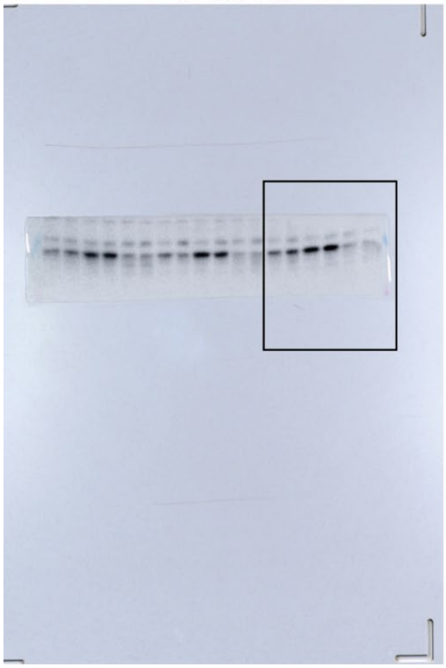

**eIF2α**

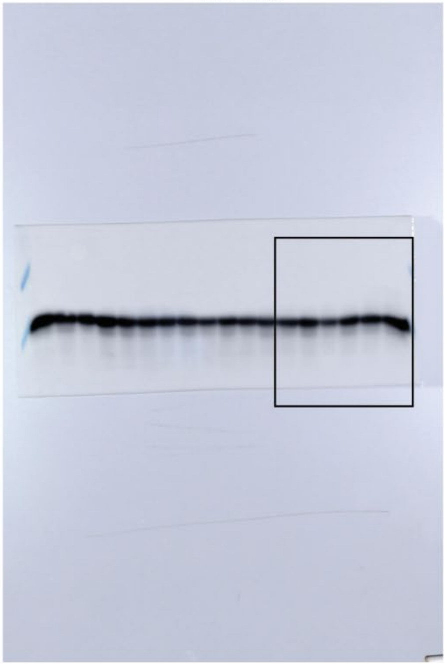

### Figure S3: B

**P-PERK**

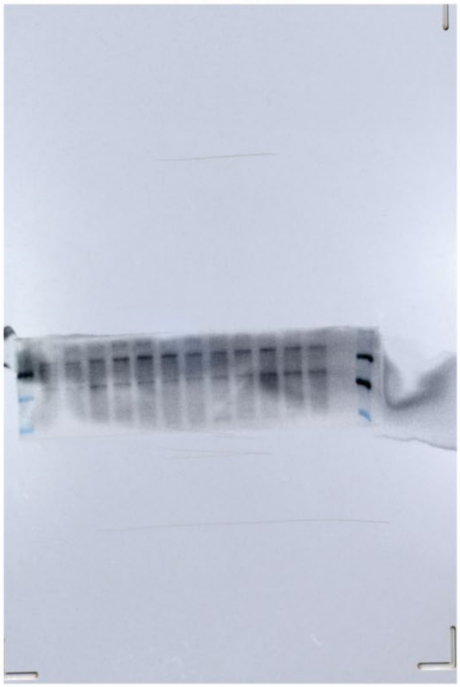

**PERK**

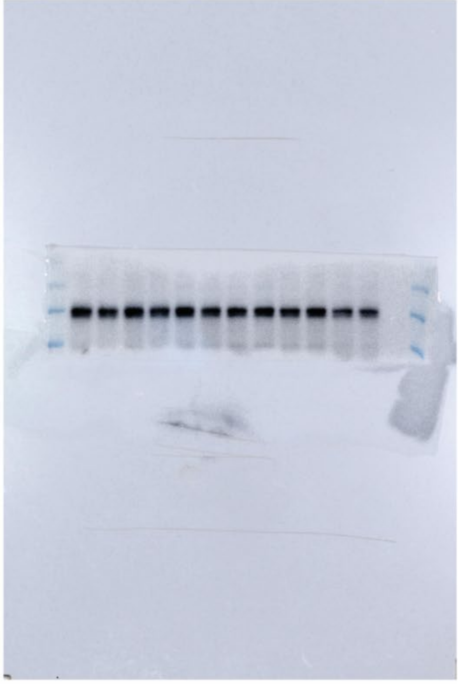

**HA**

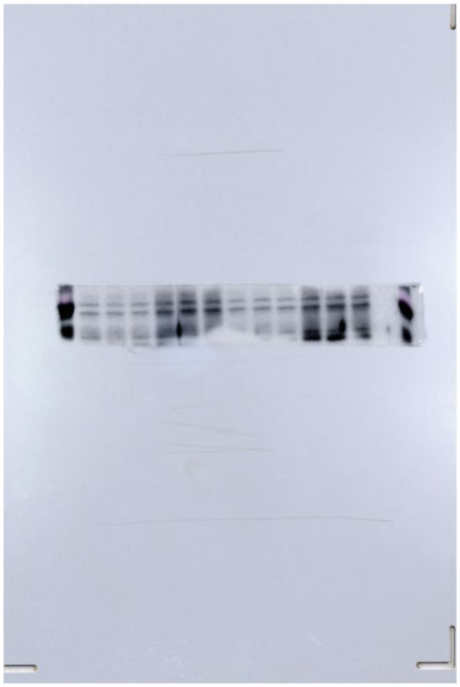

**GAPDH**

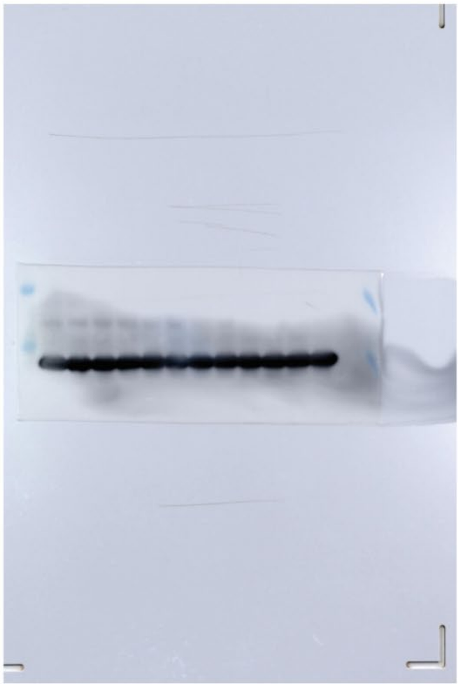

### Figure 4: I

**RPS6**

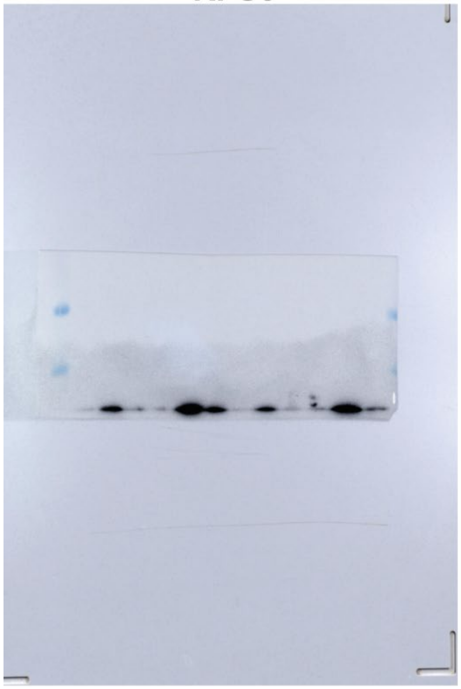

**eIF4G1**

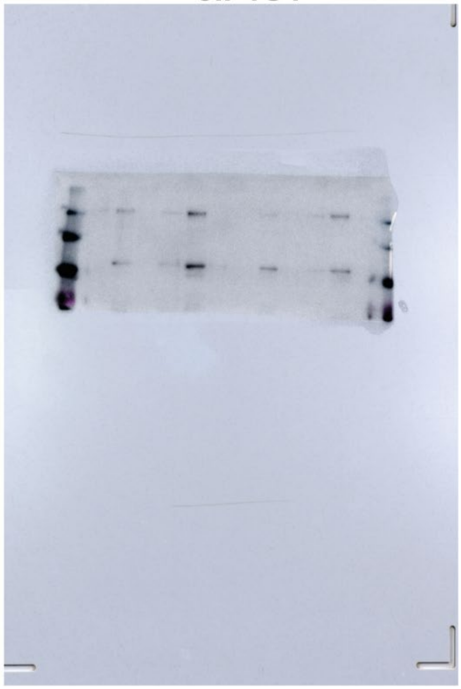

### Figure 5: A

**P-PERK**

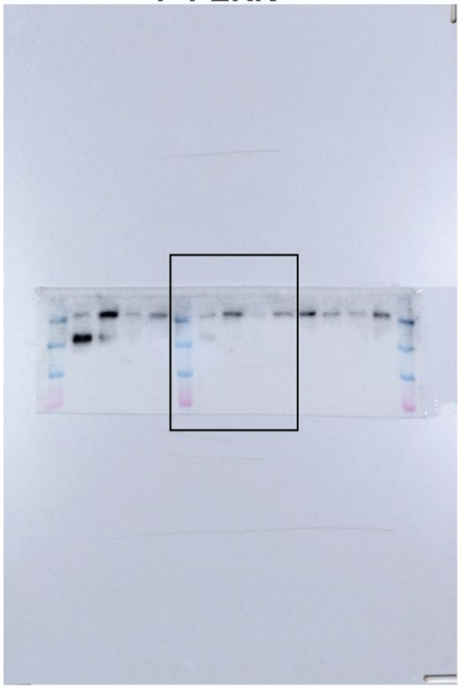

**PERK**

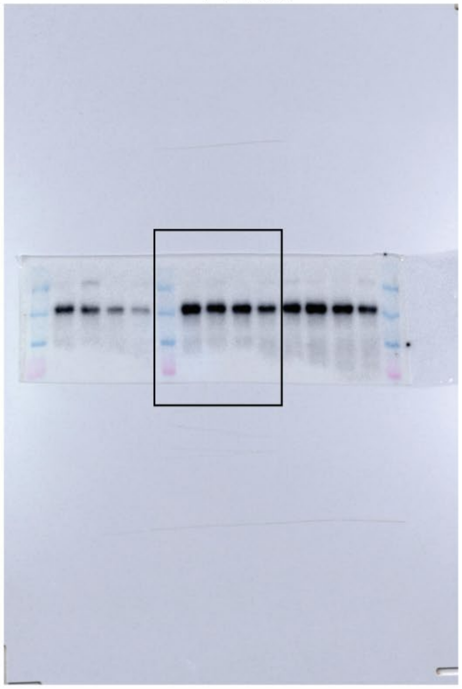

**HA**

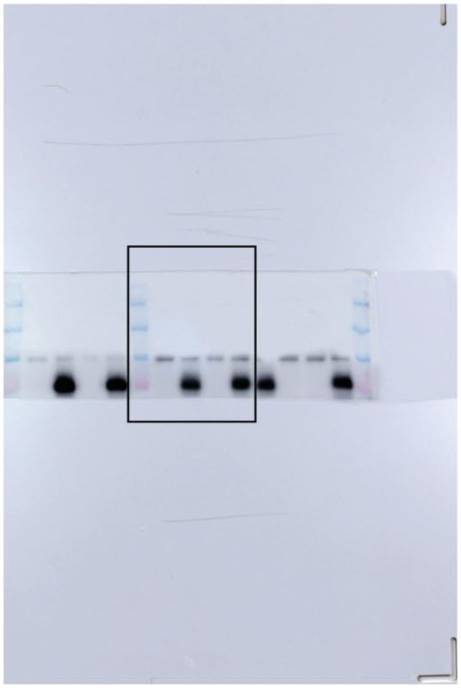

**GAPDH**

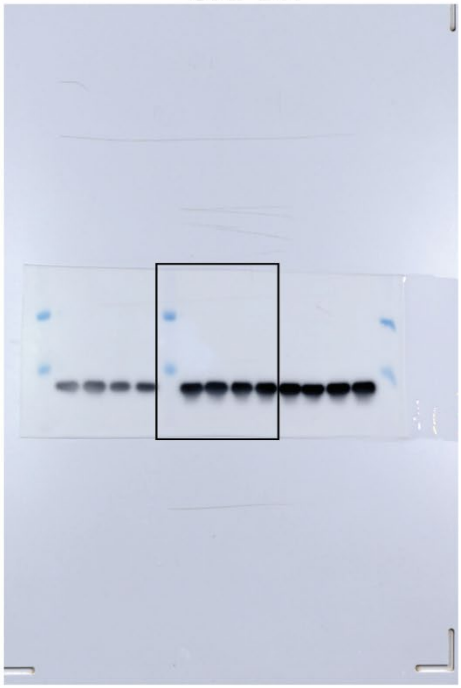

### Figure 6: B

**P-PERK**

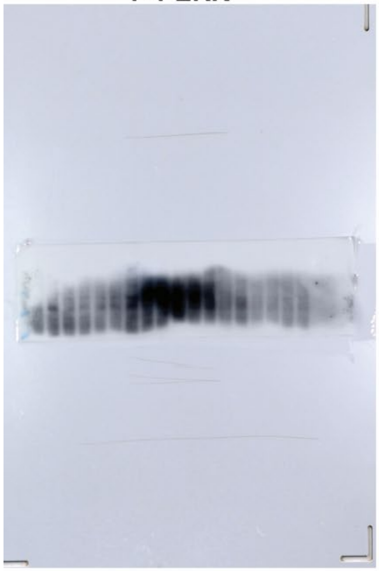

**PERK**

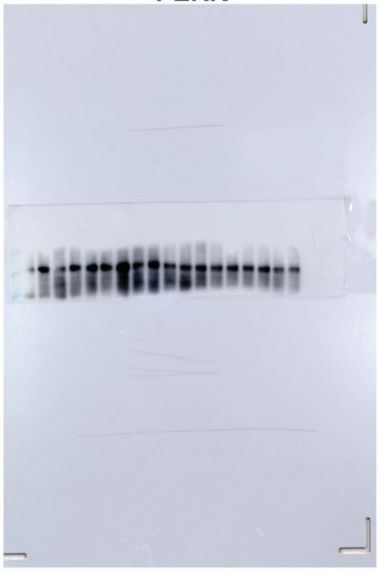

**P-eIF2α**

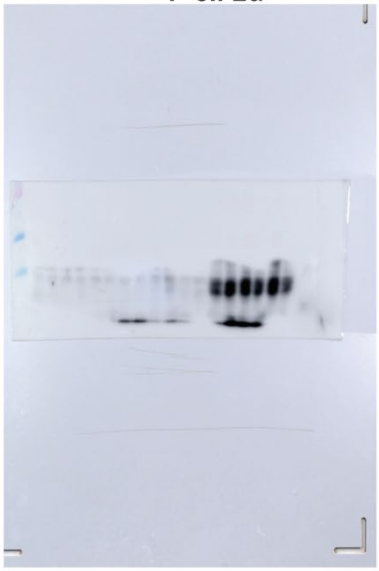

**eIF2α**

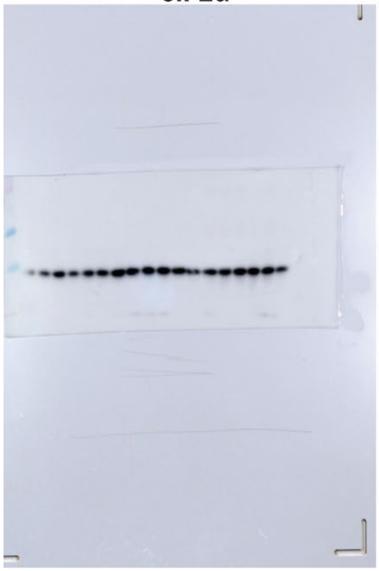

**HA**

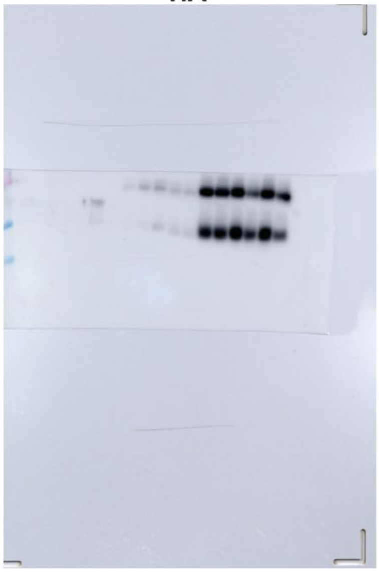

**GAPDH**

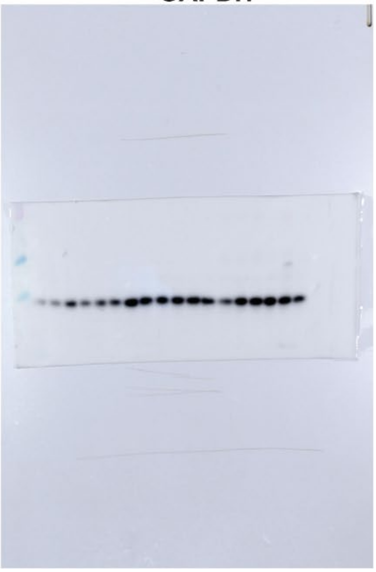

### Figure 7: B

**P-PERK**

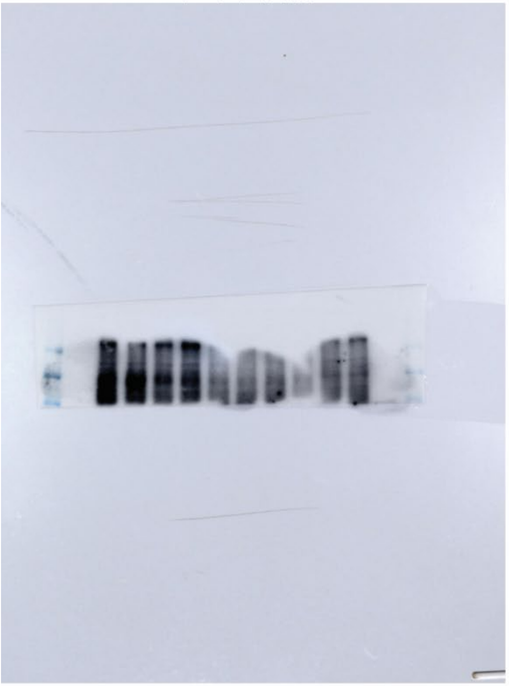

**PERK**

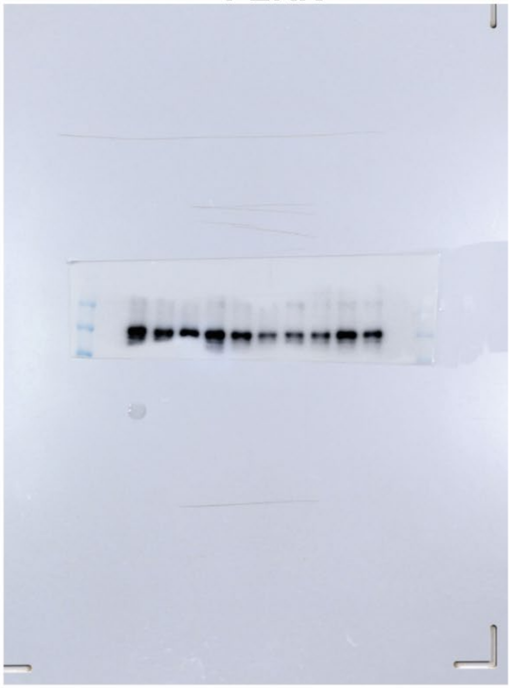

**HA**

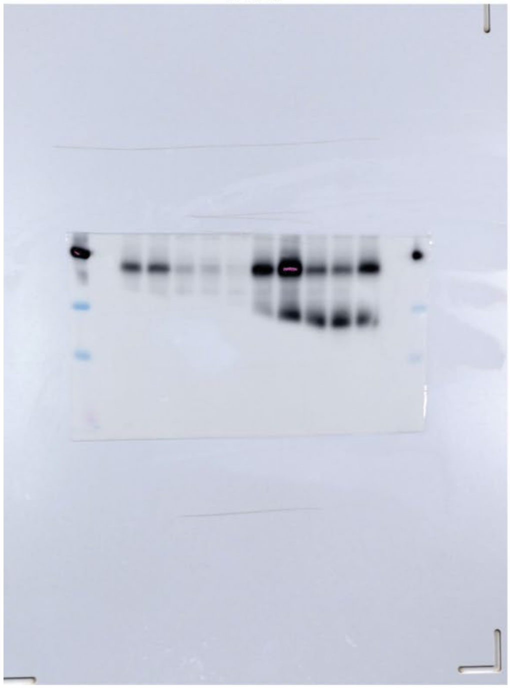

**ACTIN**

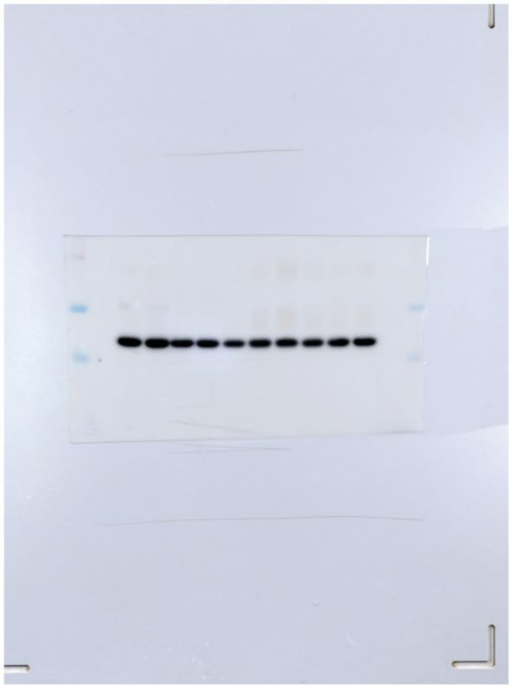

### Figure S6: B

**P-PERK**

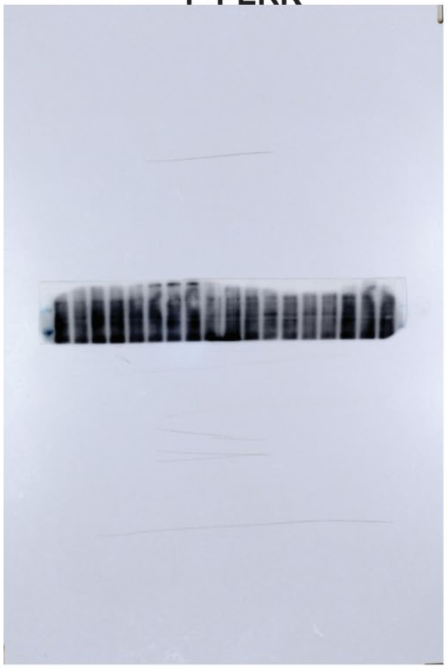

**PERK**

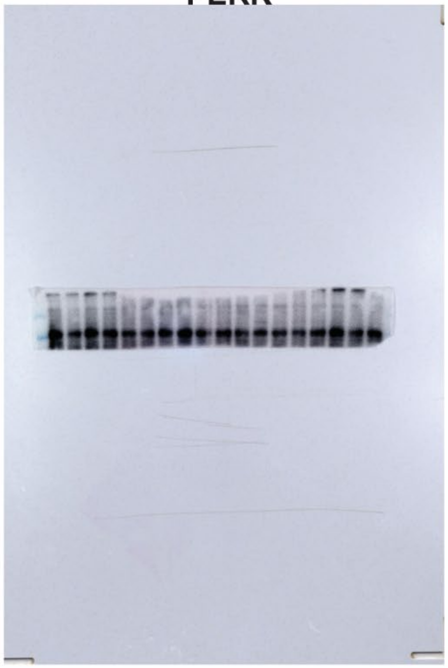

**HA**

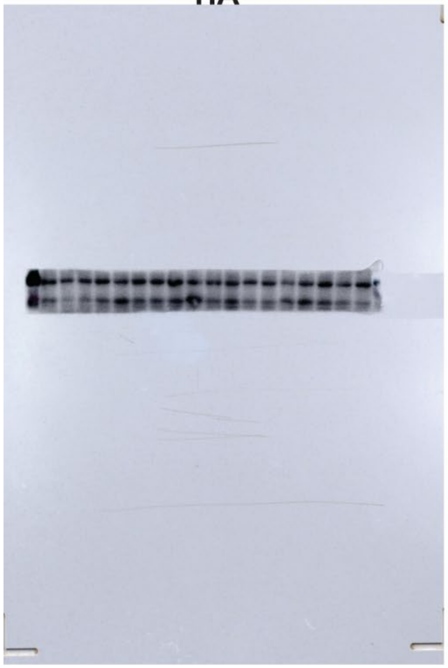

**GAPDH**

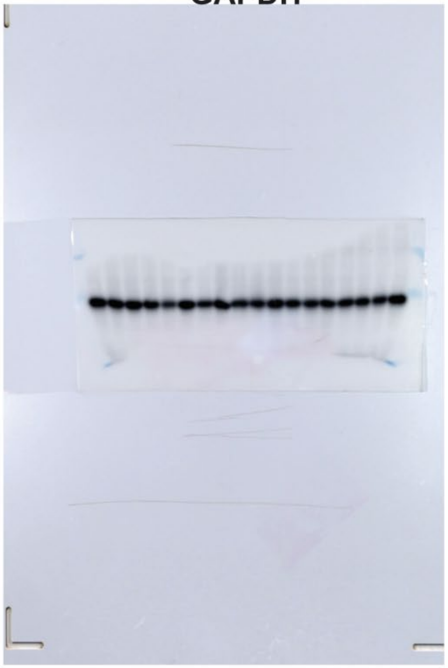
